# Molecular Endotypes Define Distinct Cellular and Tissue States in Inflammatory Bowel Disease

**DOI:** 10.64898/2026.12.14.773872

**Authors:** Crystal A. Rawlings, Szu-Chin Fu, Corneliu A. Bodea, Jeremy Huang, Samuel W. Kazer, Ingeborg M. Langohr, Michael R. Dufault, Yingnan Han, Samuel Lessard, Lu Zhang, Heming Xing, Ilan Wapinski, Maria Wiekowski, Giorgio Gaglia, Hamid Mattoo, Emanuele de Rinaldis

## Abstract

Patients with inflammatory bowel disease (IBD) exhibit considerable heterogeneity in disease presentation, course, and treatment response. To investigate whether this heterogeneity reflects distinct underlying biological states, we analyzed intestinal transcriptomic data from multiple IBD cohorts and identified three reproducible endotypes — designated *Epithelial-intact*, *Inflammatory*, and *High Fibro-inflammatory* — in both ulcerative colitis (UC) and Crohn’s disease (CD) which recapitulate known features of IBD biology across a spectrum of increasing severity. The *Epithelial-intact* endotype is characterized by relatively preserved signatures of epithelial homeostasis and lower expression of inflammatory pathways. The *Inflammatory* and *High Fibro-inflammatory* endotypes share features of barrier disruption and broad immune activation, with the latter additionally defined by stromal remodeling, lymphoid aggregate formation, and IgG^+^ plasma cell expansion. These distinctions were validated by single-cell RNA sequencing and AI-driven digital histopathology, revealing progressive shifts in cellular composition and mucosal architecture across the endotype spectrum. Endotype classification was associated with differential response to anti-TNFα, anti-α4β7 integrin, and anti-IL-12/IL-23 therapies, with the *Epithelial-intact* endotype showing the highest response rates. In UC, endotype classification discriminated early response to advanced therapy substantially better than Mayo Endoscopic Score. These findings provide a biologically grounded framework for understanding IBD heterogeneity, with the potential to inform more precise therapeutic decision-making.

**One Sentence Summary:** We developed an integrative framework combining bulk and single-cell transcriptomics with AI-driven digital histopathology to define reproducible endotypes in inflammatory bowel disease linked to distinct pathways and therapeutic response.

## Introduction

Inflammatory bowel disease (IBD) comprises a spectrum of chronic, relapsing-remitting disorders of intestinal immunity which can develop via undetermined environmental triggers in genetically pre-disposed individuals^1^. The most common IBD types, ulcerative colitis (UC) and Crohn’s disease (CD), are diagnosed based on clinical, endoscopic, and pathologic criteria, as well as laboratory testing in blood and stool ^2^. IBD patients can exhibit significant heterogeneity in disease manifestation, progression, and outcomes, including response to treatment; unfortunately, the underlying biology driving these differences remains poorly understood^3–6^.

The therapeutic landscape for moderate to severe IBD patients has expanded in recent years^7–9^, yet overall efficacy remains limited, with placebo-adjusted rates of remission at one year ranging from 11-44% in UC and from 7-35% in CD for approved therapies^10,11^. Multiple factors contribute to primary non-response (failure to achieve response during treatment induction phase), or secondary non-response (loss of response after successful induction) and mismatch between the underlying inflammatory process and drug mechanism of action is likely to be a driving factor^12,13^. Furthermore, ineffective treatment may alter the immune response, leading to harder-to-treat disease and higher rates of subsequent treatment failure^12,14,15^.

Despite extensive efforts in IBD biomarker discovery^16,17^, only a limited number of biomarkers have been adopted into clinical practice. Pharmacogenetic tests have demonstrated value in forecasting the development of anti-drug antibodies^18,19^, but no approved biomarker exists to guide selection among available therapies^20^. This gap represents a significant unmet need: without tools to match patients to the therapies most likely to benefit them, treatment selection remains largely empirical^21^, at the cost of prolonged inflammation and increased risk of disease progression in non-responding patients.

We hypothesized that intestinal gene expression profiles of IBD patients would reveal naturally occurring patient subgroups reflecting distinct underlying biological states, and investigated whether such subgrouping could help explain the observed heterogeneity in treatment response. To test this, we applied an unsupervised clustering approach to transcriptomic data from intestinal biopsies of IBD patients across multiple independent cohorts, identifying three reproducible molecular ‘endotypes’ in both UC and CD. To move beyond statistical clusters and ground each endotype in biological reality, we performed multi-modal characterization spanning transcriptional, cellular, and histological dimensions, revealing a convergent picture of the biology underlying each subgroup.

The three endotypes, designated *Epithelial-intact*, *Inflammatory*, and *High Fibro-inflammatory*, define a spectrum of increasing mucosal disruption, characterized by progressive epithelial barrier breakdown, immune activation, and stromal remodeling. In cohorts with available treatment outcome data, response rates dropped across the endotype spectrum, from *Epithelial-intact* to *High Fibro-inflammatory*. In UC, endotype assignment correlated with Mayo endoscopic sub-score (MES) but showed greater discrimination of treatment response, suggesting that endotypes may capture clinically meaningful disease information beyond endoscopic assessment alone. Together, these findings support the potential value of molecular endotyping for patient stratification and more precise therapeutic decision making in IBD.

## Results

### Unsupervised transcriptional analysis of patient biopsies identifies three reproducible endotypes in CD and UC

To determine whether gene expression profiles of IBD patients resolved into distinct subgroups, we performed separate unsupervised clustering analyses of transcriptomic data from UC colon and CD ileum biopsies, using two independent cohorts for each disease^22–25^ (Supplementary Table 1; Methods). Three clusters, designated A, B, and C, were reproducibly identified in both diseases (Fig. 1A, Fig. S1). Within each disease, cluster-defining gene expression changes were highly concordant between cohorts, supporting their biological rather than technical origin (Fig S2). Endotype distribution differed between UC and CD, with endotype A predominating in CD and endotype B in UC, while endotype C was similarly represented in both diseases (Fig. 1B). Endotype classification correlated with endoscopic disease activity scores in both diseases (Fig. 1C), consistent with a reflection of clinically meaningful differences in disease state. Moreover, endotype assignment explained biological variation beyond what endoscopic scoring or inferred sex could account for, suggesting that molecular classification captures disease-relevant information not fully reflected in either measure alone (Supplementary files S1–S2).

**Figure 1:**
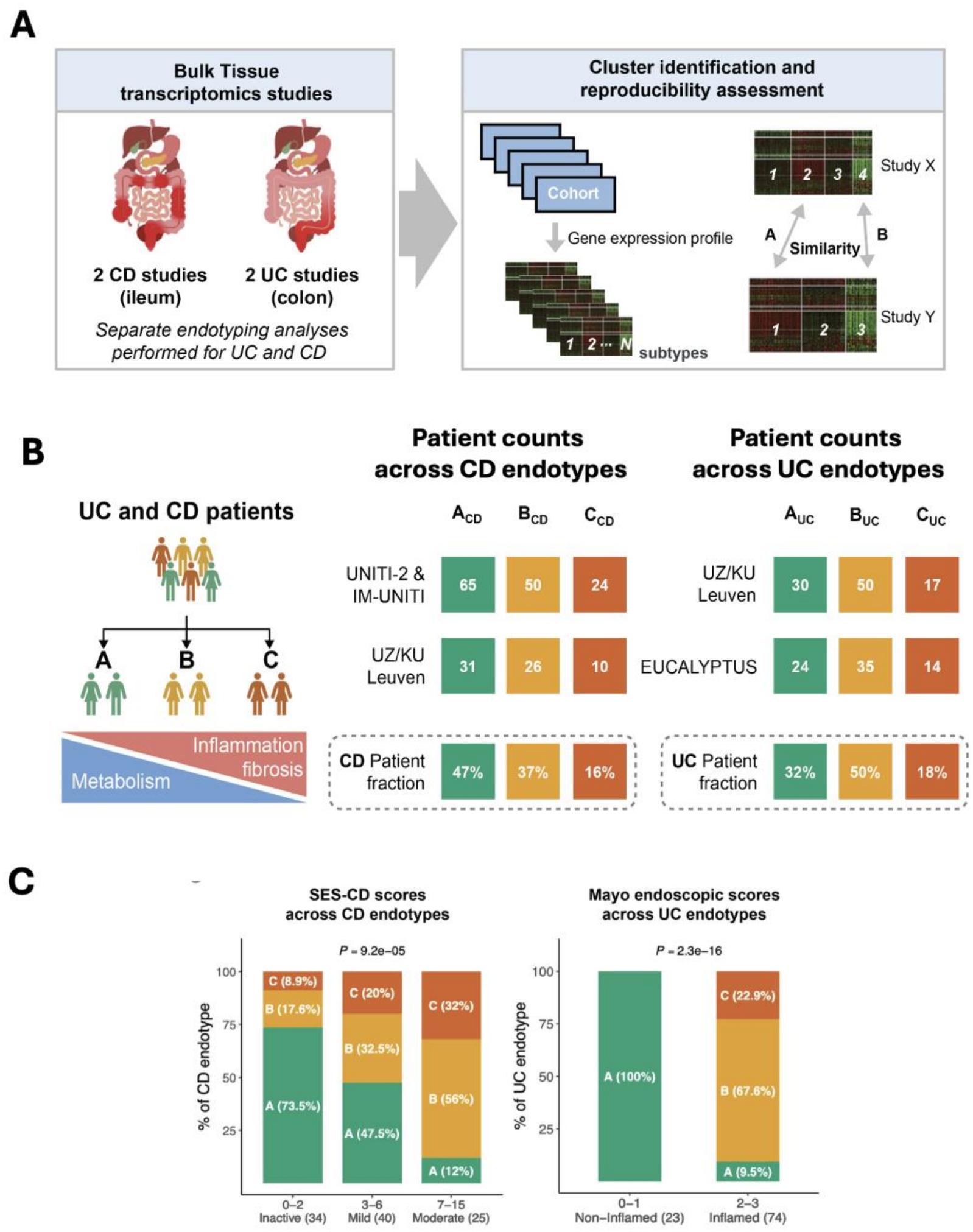
Data-driven discovery of three reproducible disease endotypes in UC and in CD. (A) Analytical workflow for endotype identification. (B) Overview CD (left) and UC (right) endotypes with patient numbers and relative fraction of population. (C) Breakdown of endotype categorization within brackets of endoscopic disease activity in CD (Simple Endoscopic Score for Crohn’s Disease, SES-CD, left) and UC (Mayo endoscopic sub-score, MES, right) for UNITI-2 & IM-UNITI and UZ/KU Leuven cohorts, respectively; Fisher’s exact test.

### A molecular gradient distinguishes the three endotypes

To interpret the data-driven endotypes in the context of known disease biology, we leveraged a curated compendium of gene expression signatures capturing key dimensions of IBD pathogenesis (see Methods). Enrichment analysis of these 200 gene sets, describing signaling pathways, cell types, disease-relevant stimuli, and histological features, across all four patient cohorts revealed striking consistency between corresponding endotypes in UC and CD (Fig. 2A), supporting the notion that the endotypes reflect fundamental, shared biological states rather than disease-specific phenomena.

**Figure 2:**
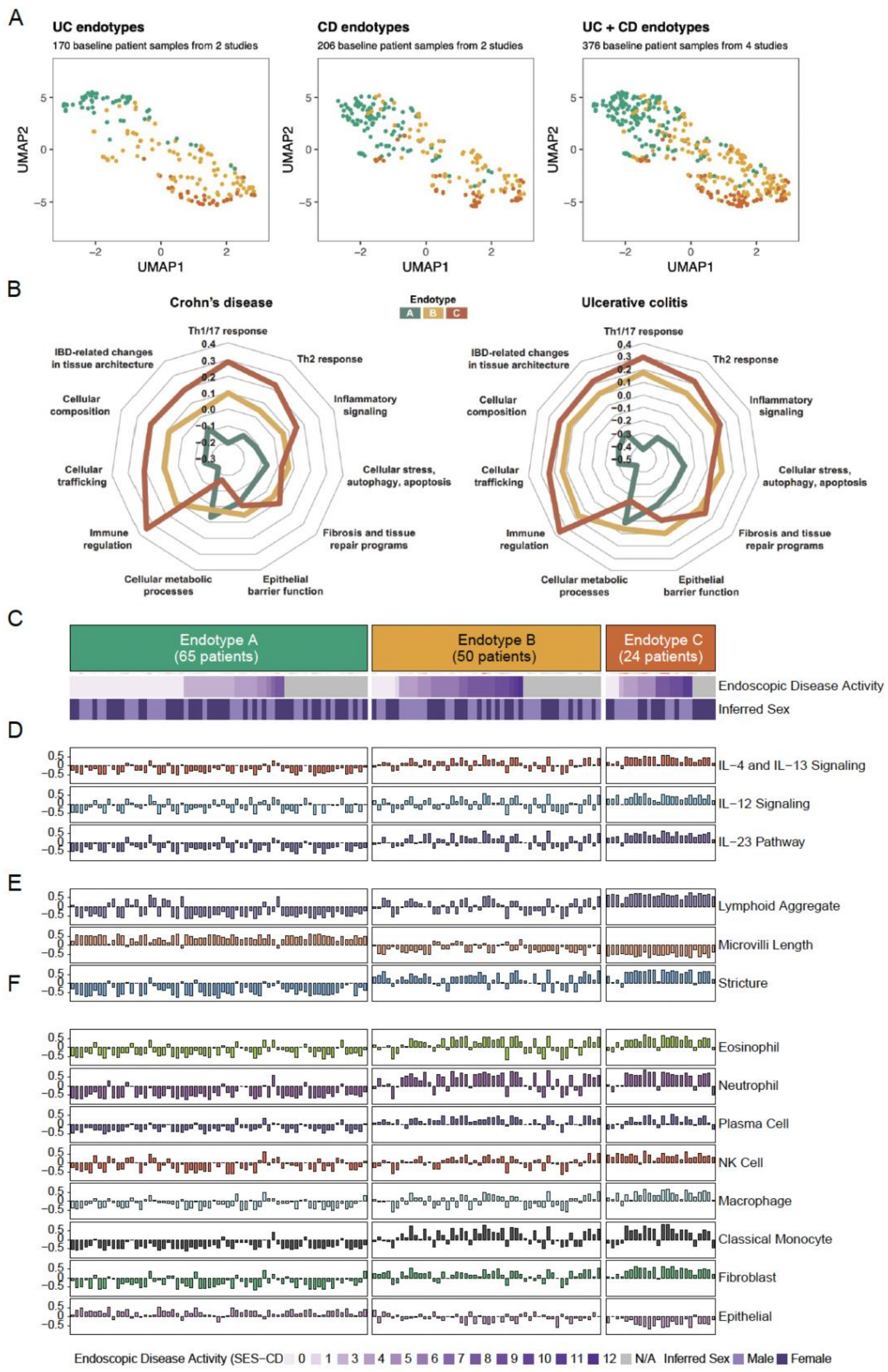
Molecular and clinical characterization of UC and CD endotypes at the cohort and patient level. (A) Uniform Manifold Approximation and Projection (UMAP) representation of UC and CD patients from initial four cohorts used for endotyping identification (Supplemental Table 1), based on GSVA analysis of the curated gene-signature compendium: (left) UC: UZ/KU Leuven and EUCALYPTUS, (middle) CD: UNITI-2 & IM-UNITI and UZ/KU Leuven, (right) all cohorts combined. (B) Average GSVA enrichments of IBD-relevant pathways for CD endotypes (UNITI-2 & IM-UNITI cohort) and UC endotypes (UZ/KU Leuven cohort). (C-F) Representative endotype composition in a CD cohort (UNITI-2 & IM-UNITI) with respect to clinical and molecular data: (C) patient endoscopic disease activity (Simple Endoscopic Score for CD, SES-CD) and inferred sex (see Methods), (D-F) patient-level endotype characterization based on gene module enrichments (GSVA) focused on transcriptomic signatures of cytokine signaling pathways (D), inferred tissue morphology (E), and disease-relevant cell types (F).

Across 11 high-level functional modules (Fig. 2B), a clear molecular gradient emerged from endotype A through to endotype C. In Crohn’s disease, endotype A was enriched for signatures associated with epithelial metabolic function, including solute carrier-mediated nutrient transport and the metabolism of fatty acids, amino acids, and retinol, as well as signatures of epithelial cell identity and intestinal epithelial microvilli integrity (Fig. 2C-F, Fig. S3a). Similar trends are observed in ulcerative colitis (Fig S3a & S3b). Together, these features are consistent with relative preservation of epithelial homeostasis in this endotype, which we designate ‘*Epithelial-intact’*.

Endotypes B and C shared features of broad immune activation, including relative enrichment of signatures related to Th1/Th17 and Th2 responses, as well as pathways associated with cellular stress and cell death (Fig. 2B). Compared to endotype A, endotypes B and C also showed marked increases in neutrophil, eosinophil, and monocyte signatures, alongside reductions in epithelial cell and intestinal microvilli modules (Fig. 2E, 2F), consistent with loss of normal epithelial character. Endotype C was further distinguished by deeper immune activation, with additional enrichment of IL-4/IL-13, IL-12, and IL-23 signaling (Fig. 2D) and increased expression of modules describing plasma cells and histological presence of lymphoid aggregates^26^ (Fig. 2E, 2F), pointing to active immune induction at the mucosal surface. Signatures of stromal involvement were also prominent in endotype C, with significant enrichment of fibroblast-associated and stricture-associated gene sets relative to endotype B (Fig. 2E, 2F), indicative of a significant fibrotic component.

Given prior evidence linking IBD-associated transcriptomic signatures to known genetic risk loci^27,28^ varied systematically across the three endotypes. In CD, candidate causal genes most highly expressed in the Epithelial-intact endotype were enriched in pathways related to intracellular trafficking, ion channel activity, and epithelial homeostasis (Fig. S4 and Supplementary table file S3), while those most highly expressed in the High Fibro-inflammatory endotype included immune checkpoint genes *TNFSF8*, *TNFRSF9*, and *CD40*, and were enriched in TNFα and IL-1β response pathways (Fig. S5 and Supplementary table file S3). In UC, candidate causal genes elevated in the inflammatory endotypes included Th1-associated genes and *IL10* together with its receptor *IL10RA*, both associated with early-onset IBD^29^ (Supplementary table file S4). These expression patterns suggest that endotype biology is concordant with the functional categories of IBD genetic risk, though the relationship between variant effects and endotype-level gene expression warrants further investigation.

### CD endotypes exhibit different cellular patterns and altered cellular phenotypes

To better resolve the cellular basis of endotype biology, we interrogated a large-scale scRNA-seq dataset derived from terminal ileum biopsies of 105 CD patients in a real-world setting^30^. Patients were assigned to endotypes using a trained classifier applied to their pseudobulk transcriptomic profiles, yielding proportions broadly consistent with those observed in the discovery cohorts.

Bulk transcriptomic patterns were also recapitulated at the single-cell level: both inflammatory endotypes showed significantly reduced proportions of epithelial cells and increased neutrophil abundance relative to the *Epithelial-intact* endotype (Fig. 3B). The *Inflammatory* endotype additionally showed elevated non-classical monocytes, whereas the *High Fibro-inflammatory* endotype was uniquely enriched for naïve CD4+ T-cells and naïve B-cells, consistent with the presence of local immune induction sites such as lymphoid aggregates.

**Figure 3:**
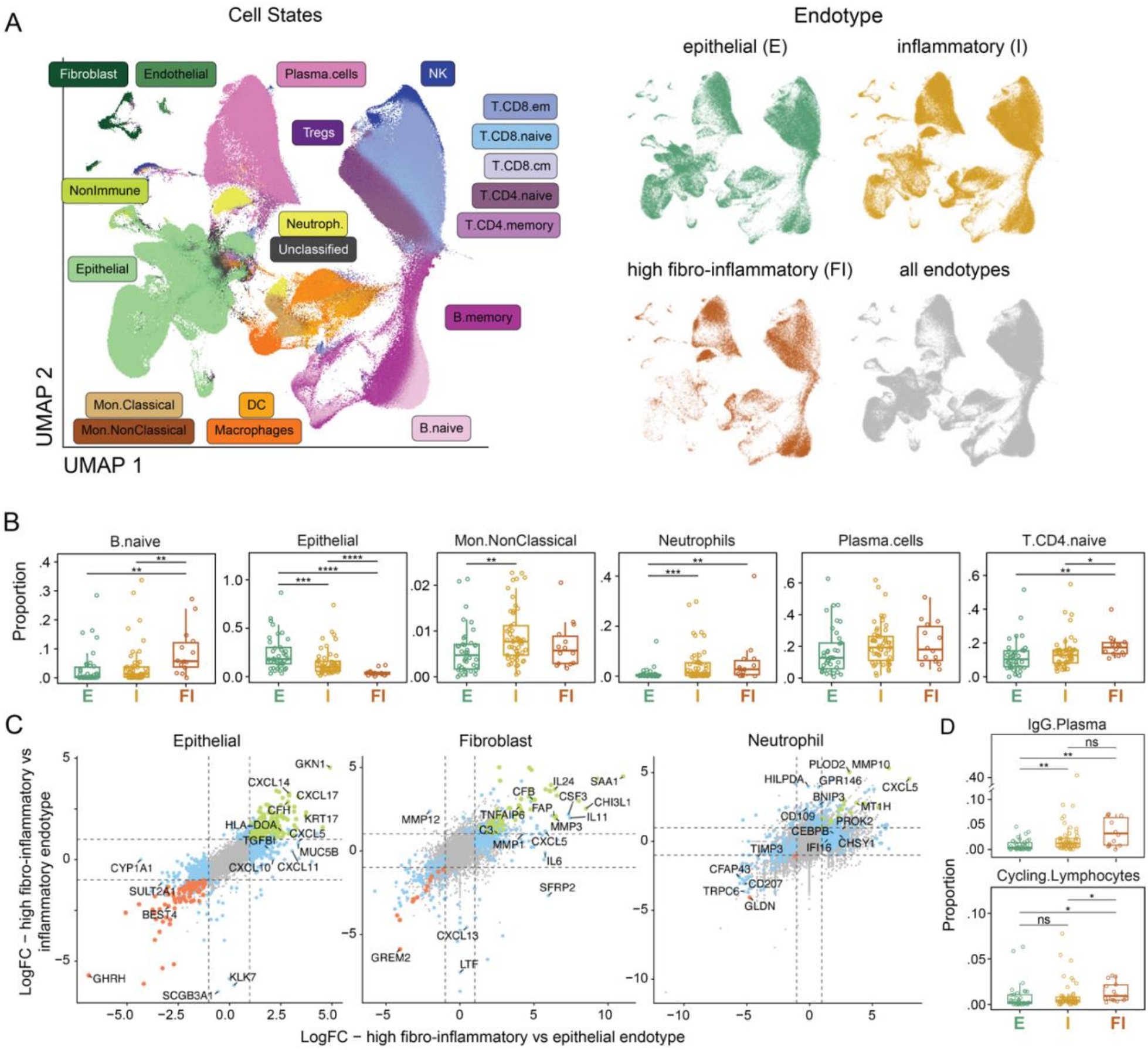
Characterization of CD endotypes at the single cell level. (A) UMAP of all cells in the dataset annotated by SignacX-classified cell types (left) and split by endotype (right); endotype assignment yielded 38 Epithelial-intact (36%), 53 Inflammatory (51%), and 14 High Fibro-inflammatory (13%) patients. (B) Proportion of key cell types split by endotype (unpaired Mann-Whitney test significance, *\*<0.05, **<0.01, ***<0.001. (C) Log-fold change (LogFC) plots depicting differentially expressed genes between endotypes for epithelial cells (left), fibroblasts (middle), and neutrophils (right); point color indicates significance and direction: blue dots: |logFC| ≥ 1 and FDR < 0.01 for one comparison; red dots: logFC ≤ –1 and FDR < 0.01 for both comparisons; green dots: logFC ≥ 1 and FDR < 0.01 for both comparisons). (D) Proportions of key significantly differentially abundant subsets identified by Milo split by endotype (unpaired Mann-Whitney test significance: *<0.05, **<0.01, ***<0.001)*.

Differential gene expression analysis on a per-cell-type basis revealed broad transcriptional changes across endotypes, with neutrophils showing the most substantial alterations (Fig. S6A-C). Focusing on epithelial cells, fibroblasts, and neutrophils as representatives of the mucosal barrier, stromal, and immune compartments, both inflammatory endotypes shared a consistent pattern of transcriptional dysregulation (Supplementary table file S5). Epithelial cells upregulated expression of chemokines that attract neutrophils (*CXCL5*) and T-cells (*CXCL10*, *CXCL11*), while downregulating expression of genes involved in xenobiotic metabolism (*CYP1A1*), bile acid/glycogen synthesis (*FGF19, SULT2A1*), and cholesterol transport (*APOA1*), reflecting a shift from homeostatic to pro-inflammatory function. Fibroblasts expressed elevated inflammation-associated markers including *IL6*, *IL11*, *TNFAIP6*, *CSF3*, and *MMP1*, as well as *CXCL5*, implicating stromal cells in sustaining neutrophil recruitment^31–33^. Neutrophils showed upregulation of interferon-response genes (*IFI16, CEBPB, IFNAR1, DDX58, STAT3*) and elevated B-cell activating factor (*TNFSF13B*), suggesting a supporting role in B-cell engagement (Fig. 3C).

The *High Fibro-inflammatory* endotype was distinguished by additional cell-type-specific transcriptional changes indicative of more advanced mucosal pathology. Epithelial cells expressed higher levels of *CXCL17* ^34^ *and KRT17* ^35^, markers of epithelial stress and dedifferentiation that are characteristically elevated in bowel cancer and in epithelium responding to chronic inflammatory injury. Fibroblasts showed elevated expression of genes involved in extracellular matrix (ECM)-remodeling (e.g., *SAA1, SAA2, CHI3L1, MMP3,* and *FAP*), consistent with an activated, pro-fibrotic stromal state. Neutrophils expressed ECM-remodeling genes *MMP10*, *MT1H*, and *PLOD2*, alongside *CXCL5*, a neutrophil-recruiting chemokine, pointing to a coordinated role with fibroblasts in matrix degradation, collagen remodeling, and further immune infiltration.

Unsupervised differential cell abundance analysis using *Milo*^36^ identified 22 differentially abundant subsets (Supplementary Methods; Fig. S6D-E) with two cell subsets specifically enriched in the *High Fibro-inflammatory* endotype: IgG^+^ plasma cells and cycling lymphocytes (Fig. 3D).

Intestinal IgG^+^ plasma cells produce antibodies targeting commensal microbiota and self-antigens^37^, are expanded in IBD mucosa^38^, and have been associated with lack of response to anti-TNFα therapy in CD patients^39^, while enrichment of cycling lymphocytes points to active local immune expansion. Taken together, the single-cell transcriptional results paint a picture of the *High Fibro-inflammatory endotype* as a state of advanced mucosal pathology: an epithelium responding to chronic insult, an activated stromal compartment driving matrix remodeling, and an expanding immune infiltrate characterized by inflammation-driven IgG class switching and local lymphocyte proliferation.

### Histopathology provides tissue-level validation of the endotype classification

Several of the molecular distinctions between endotypes described above, including differences in epithelial integrity, immune cell infiltration, and stromal changes, have well-established histological correlates. To investigate endotype-specific features in the context of tissue architecture, we utilized matched bulk RNA-seq profiles and digitized H&E-stained colon biopsy sections from 115 UC patients in the real-world SPARC IBD cohort^40^ (see Supplemental Methods). Endotype labels were assigned from transcriptomic profiles using a validated classifier (Supplemental Methods; Supplementary table file S6), and quantitative histopathological features were extracted using the AI-driven PathAI IBD Explore (v1.3) platform^41^ (Fig. 4A, Supplementary table file S7).

**Figure 4:**
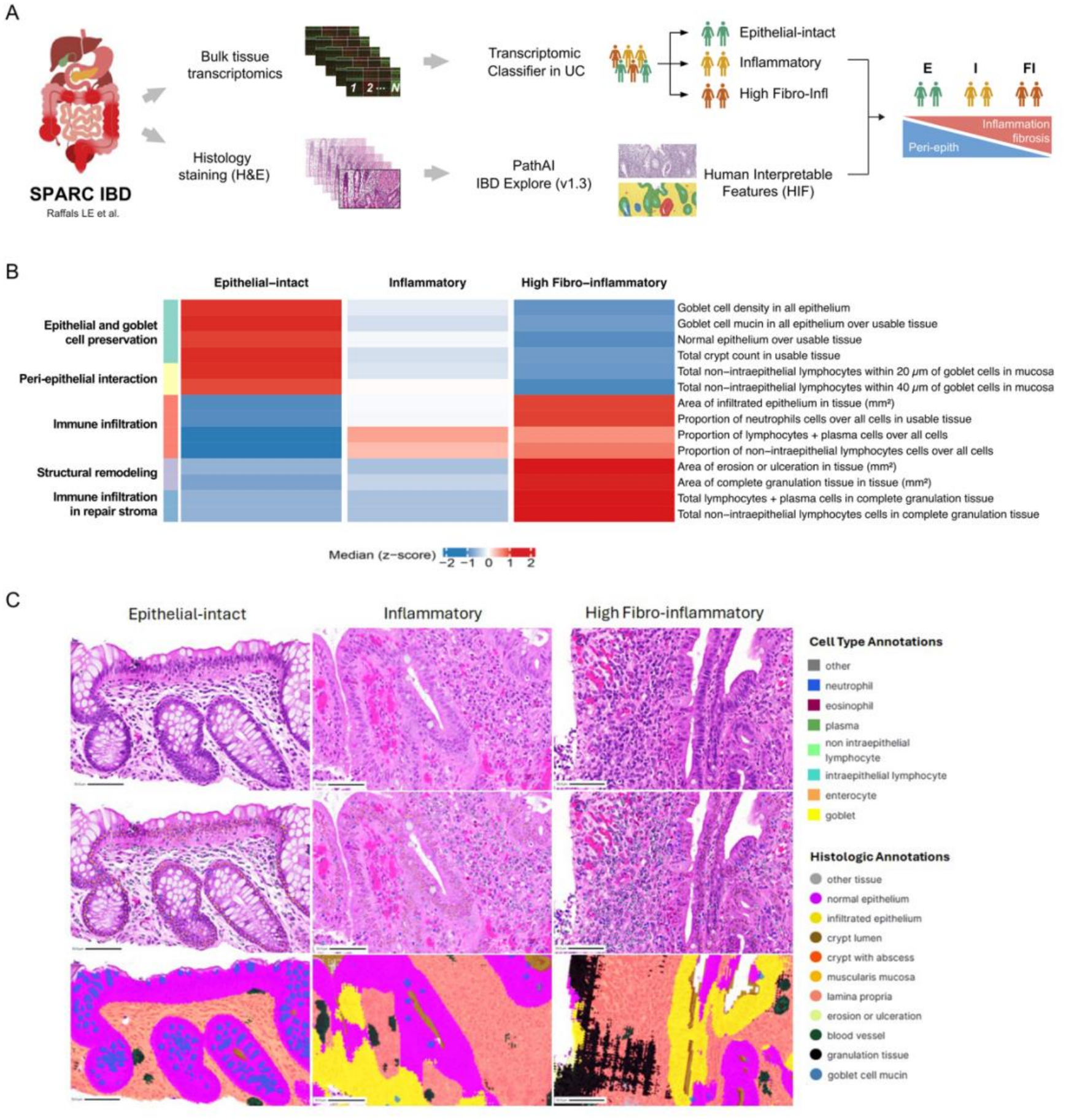
Integration of transcriptomic endotypes with AI-derived histopathology reveals distinct tissue states across patient subpopulations in UC. (A) Endotype classification was performed using bulk transcriptomic profiles from UC patients in the SPARC IBD cohort and corresponding H&E–stained biopsies were analyzed (PathAI IBD Explore, v1.3) to extract Human Interpretable Features (HIFs) capturing epithelial integrity, immune infiltration, and stromal remodeling. (B) Heat map of representative HIFs grouped by biological processes; color scale indicates median standardized z-scores. (C) Representative H&E images for Epithelial-intact, Inflammatory, and High Fibro-inflammatory endotypes with overlaid cell type and histologic annotations.

The histopathological findings recapitulated the molecular gradient, revealing a progressive deterioration of mucosal architecture from *Epithelial-intact* to *High Fibro-inflammatory*. The *Epithelial-intact* endotype displayed the greatest proportion of normal epithelium, with higher crypt counts, enterocyte and goblet cell density, and mucin area, reflecting preserved absorptive and secretory epithelial architecture. The preservation of goblet cells is particularly notable, as these cells are essential for mucus production and barrier maintenance. Both inflammatory endotypes showed marked reductions in goblet cell density and mucin area, alongside expansion of immune infiltrates including neutrophils, lymphocytes, and plasma cells – mirroring the bulk and single-cell transcriptomic findings (Fig. 3B).

The *High Fibro-inflammatory* endotype presented the most severe tissue phenotype: goblet cells were nearly absent, and the epithelium was extensively infiltrated. Furthermore, the expanded presence of neutrophils accompanied increases in ulceration and granulation tissue, reflecting ongoing cycles of mucosal injury. These repair zones were additionally enriched for lymphocytes and plasma cells, consistent with the IgG^+^ plasma cell and cycling lymphocyte enrichment observed in the CD single-cell analysis (Fig. 3D), and indicative of chronic cycles of mucosal damage with ineffective repair. Although direct quantification of fibrosis was not possible from the IBD Explore v1.3 platform, a gut-specific core fibrotic transcriptomic signature (FIBSig)^42^ was enriched in colon from the non-responsive endotypes (Fig. S7), confirming a fibrotic component in these patients at the gene expression level. The presence of granulation tissue comprising fibroblast proliferation, ECM deposition, and vascular ingrowth (Fig. 4C) intersects with the ECM-remodeling transcriptional programs observed in fibroblasts and neutrophils from the single-cell CD data, reinforcing biological coherence between molecular and histological pathology across both diseases.

Collectively, the histopathological findings provide tissue-level validation that the three molecular endotypes correspond to distinct and biologically meaningful states of mucosal pathology: from preserved epithelial architecture in the *Epithelial-intact* endotype, through progressive immune infiltration in the *Inflammatory endotype*, to extensive structural disruption and stromal remodeling in the *High Fibro-inflammatory* endotype.

### Endotype classification is associated with differential response to advanced therapies

Having established the biological coherence of the three endotypes across molecular, cellular, and histological dimensions, we next examined whether baseline endotype assignment was associated with differential response to approved advanced therapies. We evaluated three major therapeutic classes — anti-TNFα, anti-α4β7 integrin, and anti-IL-12/IL-23 — using reported clinical outcomes from two controlled cohorts, one each in UC and CD, with available response data (Table S8 and Supplementary Tables 2).

UC patients responding to infliximab (anti-TNFα) and vedolizumab (anti-α4β7 integrin) decreased progressively from *Epithelial-intact* to *Inflammatory* and *High Fibro-inflammatory* endotypes (Fig. 5A), consistent with increasing disease activity and immune activation across the endotype spectrum. A similar directional trend was observed for CD patient response to ustekinumab (anti-IL-12/IL-23), although this association did not reach statistical significance (Fig. 5B).

**Figure 5:**
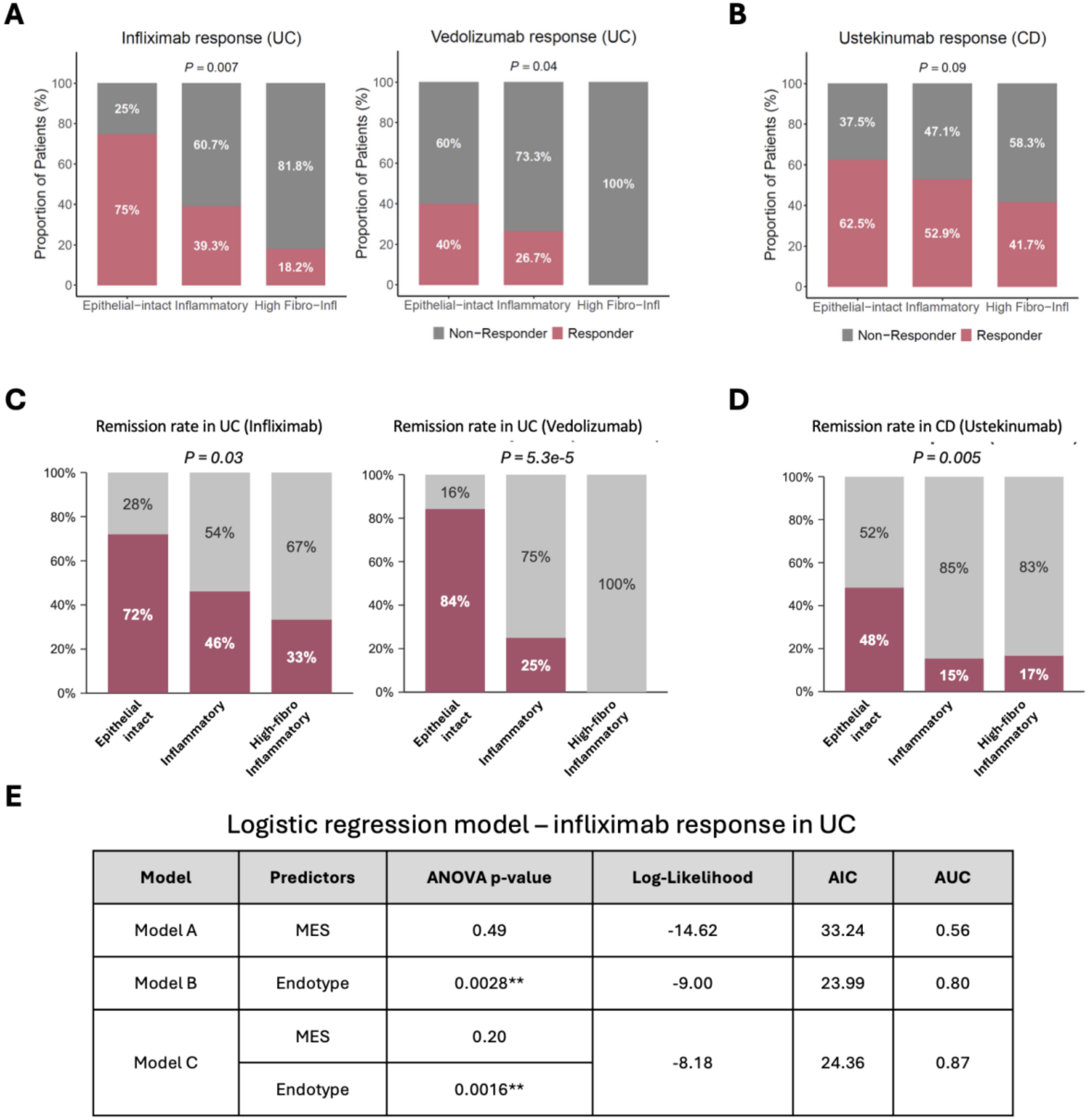
Association of UC and CD endotypes with response to advanced therapies. (A) Ratios of actual observed responders to non-responders across UC endotypes for infliximab (GSE73661 & GSE23597) and vedolizumab (GSE73661) and (B) CD endotypes for ustekinumab (GSE112366) treatments. (C) Ratios of SPARC IBD patients showing remission to non-remitters across UC endotypes for infliximab and vedolizumab and (D) CD endotypes for ustekinumab treatments. P-value from Cochran-Armitage trend test. (E) Comparisons of model-fit and discrimination for observed infliximab treatment response across MES-alone, Endotype-alone, and Endotype+MES logistic regression models . AIC, Akaike Information Criterion. AUC, area under the receiver operating characteristic curve. ANOVA, analysis of variance

We next evaluated these associations in the independent, real world SPARC IBD cohorts (Table S8). UC and CD patients were followed longitudinally outside of a controlled clinical-trial setting. Endotype classification was performed using validated disease-specific transcriptomic classifiers, and post-treatment remission was defined endoscopically for each disease (Mayo endoscopic score of 0 for UC; SES-CD ≤ 2 for CD; see Methods). Despite differences between these independent cohorts, endotype classification showed reproducible associations with clinical outcome following infliximab and vedolizumab treatment in UC, and concordant trends in following ustekinumab treatment in CD (Fig. 5C, D and Fig. S8).

To assess the ability of endotype classification to discriminate treatment response, we compared three logistic regression models: endotype-alone, MES-alone, and endotype + MES. Among UC patients treated with infliximab and assessed for endoscopic response, endotype classification predicted treatment response (AUC 0.80, p=0.0028) and outperformed MES alone, which showed no significant association (AUC 0.56, p=0.49) (Fig. 5E). The combined MES + endotype model achieved the highest discrimination (AUC 0.87), with endotype remaining significantly associated with response (p=0.0016). In the CD patients enrolled in the UNITI-2 trial for ustekinumab, neither SES-CD nor endotype showed a statistically significant association with response, potentially reflecting the limited sample size (see Discussion and Fig. S9).

Together, these findings support an association between the biological state captured by endotype classification and response to advanced therapies. Increasing epithelial barrier disruption, inflammatory activity, and fibro-inflammatory remodeling were associated with lower likelihood of treatment response. These results support further evaluation of endotype classification as a candidate biomarker for patient stratification and treatment selection.

## Discussion

The expansion of therapeutic options in IBD would appear, on its face, to represent increased clinical opportunity. However, considerable heterogeneity in response to advanced therapies, when averaged across populations, has translated to modest overall efficacy rates, suggesting that simply increasing the number available mechanisms is insufficient without a framework for matching patients to the right therapy. This gap carries a clinical cost, which physicians know all too well. Prolonged uncontrolled disease activity accelerates disease progression and reduces the effectiveness of subsequent therapies ^43,44,^while currently available prognostic markers such as C-reactive protein and fecal calprotectin lack the specificity needed to inform treatment choice^45^. Therapeutic drug monitoring can identify loss of response^46^, but no approved classification scheme exists to match patients to therapies based on their underlying disease biology^47^.

The three endotypes described here - *Epithelial-intact* (A), *Inflammatory* (B), and *High Fibro-inflammatory* (C) - represent a biologically coherent and clinically relevant taxonomy of IBD. Each endotype reflects a distinct biological state, and together they define a spectrum of increasing disease severity characterized by progressive epithelial barrier disruption, immune activation, and stromal remodeling. Critically, this classification was consistent across independent cohorts, across UC and CD patients, and demonstrated across multiple analytical techniques, lending confidence to its biological validity. By identifying biological states associated with different likelihood of response to individual therapies, this framework has the potential to reduce exposure to ineffective treatment and to inform the design of future trials targeting the distinct biological features of each endotype.

Each of the three endotypes presents a distinct biological profile with implications for disease management and therapeutic strategy. The *Epithelial-intact* endotype is defined by relative preservation of epithelial cells, enrichment of associated homeostatic gene programs and more quiescent inflammation, when compared to the other endotypes. The high goblet cell density and intact crypt architecture observed histologically are consistent with functional mucosal barrier maintenance. Whether a comparatively intact epithelial barrier contributes to higher therapy response rates observed in this endotype, perhaps by rendering patients more amenable to restoration of immune homeostasis by anti-inflammatory agents, warrants direct investigation. The *Inflammatory* endotype is characterized by barrier disruption and broad immune activation across Th1, Th2, and Th17 axes, with structural cells actively sustaining immune infiltration through chemokine secretion. Importantly, the absence of dominant stromal remodeling in this endotype may define a therapeutic window in which effective intervention could potentially prevent progression to the high fibro-inflammatory state. Whether these states represent stages along a longitudinal disease trajectory, and whether effective treatment can prevent transition toward a *High Fibro-inflammatory* phenotype, will require longitudinal investigation. The *High Fibro-inflammatory* endotype represents the most severe biological state, distinguished by evidence of extensive ECM remodeling, lymphoid aggregate formation, IgG^+^ plasma cell expansion, and an actively expanding inflammatory infiltrate. The near-complete depletion of goblet cells and extensive granulation tissue observed histologically reflect chronic, ineffective mucosal repair. This raises the hypothesis that approved therapies may be insufficient in isolation for this endotype, and that approaches additionally targeting epithelial regeneration and stromal remodeling may provide greater therapeutic benefit.

Several findings from this study extend and reinforce prior work. The enrichment of IgG^+^ plasma cells in the *High Fibro-inflammatory* endotype is consistent with the previously described association of IgG-producing cells with anti-TNFα treatment resistance^39,48^. The identification of inflammation-associated fibroblast markers (including *IL-6*, *IL-11*, *CXCL5*, *MMP1*, and *FAP*) as well as ECM-modulating gene expression in this endotype is consistent with recent spatial transcriptomic characterization of inflammatory fibroblasts in CD, which localize to immune cell-rich mucosal ulcers and adopt a pro-inflammatory state that, *in vitro*, is epigenetically stabilized and not reversed by neutralization of TNF, OSM, IL-1β, or IL-17A once polarized^49^. Co-expression of the neutrophil-recruiting chemokine *CXCL5* across fibroblasts, epithelial cells, and neutrophils of both inflammatory endotypes further connects our findings to the IL-1-driven stromal-neutrophil pathotype associated with anti-TNF nonresponse^50^, providing further rationale for investigating therapeutic approaches targeting stromal remodeling in patients with the *High Fibro-Inflammatory* endotype.

A recent study proposed transcriptomic subtypes of UC and CD based on unsupervised clustering of biopsy samples^51^, highlighting the potential of endotype-driven stratification. The present study builds on and extends this work by prioritizing cross-cohort reproducibility of the endotypes described and systematically describing their association with endoscopic activity, cellular and morphological features and, importantly, response to treatment.

With respect to clinical translation, our analyses show that molecular endotype classification is associated with differential response to anti-TNFα, anti-α4β7 integrin, and anti-IL-12/IL-23 therapies, with the *Epithelial-intact* endotype showing the highest response rates across all treatment classes with accessible data.

In UC, molecular endotype showed substantially greater discrimination of early infliximab response in UC than Mayo Endoscopic Score (AUC 0.8 vs. 0.56), suggesting that transcriptomic stratification captures clinically meaningful information not reflected by endoscopic severity alone. In CD the association with treatment response did not reach statistical significance in the available dataset, where sample size limited statistical power; however, the direction of association was consistent across diseases and therapy classes.

Together, these findings provide a biologically grounded and reproducible framework for understanding IBD heterogeneity, while providing evidence that molecular disease states may also inform differences in therapeutic response. Validation in larger, well-annotated prospective cohorts will enable refinement of the endotype definitions, broader assessment of their generalizability, and establishment of clinical utility. Development of deployable endotype classifiers represents an important next step toward translating this framework into IBD patient care. Together, these findings provide a strong foundation for precision medicine strategies informed by molecular endotyping in IBD.

## Methods

### CAFÉ framework: identification of reproducible disease endotypes based on whole-genome expression profiling of patient samples

For a given disease we build a collection of transcriptome profiling data from multiple cohorts, and these multiple cohorts can help to evaluate the reproducibility of our identified disease endotypes. In addition to transcriptomic profiling, data such as patient demographics, clinical measurements and treatment responses can inform the characterization of different disease endotypes.

Once we have the transcriptomic profiling data from multiple cohorts with the disease, an unbiased, data-driven approach is applied for the identification and characterization of disease endotypes. We have formalized this approach in our CAFÉ framework (**C**lustering **A**nalysis **F**or **E**ndotypes), which includes three steps.

The first step involves an unbiased clustering analysis to identify patient clusters in each cohort. Starting with transcriptome profiling data of disease tissue, a k-means clustering analysis coupled with GAP statistic is used identify subgroups of patients within each cohort. The number of clusters (K) for each cohort is determined with GAP statistic. Each dataset (or cohort) is analyzed independently to identify subgroups of patients from each dataset.

The second step involves a systematic subgroup matching across multiple cohorts for the identification of reproducible disease endotypes. To match patient subgroups from different study cohorts, a systematic comparison between all subgroups from all cohorts are done and subgroups from each cohort are grouped into aggregated subtypes (endotypes) that are stable and consistently present in multiple cohorts. This systemic comparison is done by looking at the concordance or correlation of subgroup specific gene expression changes. Subgroups of patients from different cohorts are considered as a match (with similar gene expression characteristics) and grouped into endotypes when they are reciprocally the best hit with Pearson correlation coefficient greater than 0.5.

The third step includes the characterization of candidate disease endotypes. Once disease endotypes are identified across multiple study cohorts, they can be further characterized by associated clinical features, multiple gene modules (for example, relating to tissue morphology, cellular functions and pathways) and response to therapies.

### Endotype identification in UC and CD

We have leveraged CAFÉ for patient stratification and disease subtype characterization in IBD using the gene expression profiling data from patients of multiple published study cohorts; 2 in CD (GSE75214, GSE112366) and 2 in UC (GSE59071, GSE72819). The expression data were extracted from QIAGEN OmicSoft DiseaseLand which employs standardized workflows, manual curation, and controlled vocabulary to ensure consistency across datasets. The CAFÉ pipeline includes three steps.

Firstly, a k-means clustering analysis is done to identify clusters from each study cohort. The GAP statistic method from R package “cluster” was used to estimate the optimal number of clusters. GAP statistics estimated the number of clusters by comparing changes in within-dispersion with expectation from a simulated reference null distribution, as established by Tibshirani (2002)^12^. Further details of this method and clustering results for UC and CD are provided in Fig. S1. In exploring CD, our analysis identified three distinct molecular clusters (k = 3). A similar approach in ulcerative colitis (UC) likewise revealed three clusters (k = 3), as depicted in Fig. 1B and Fig. S1. Notably, the k-means clustering analysis was conducted using the expression data of the topmost variable genes, selecting N=4000 for UC and N=5000 for CD, thereby enhancing computational efficiency without compromising analytical depth.

In the second step, cluster-specific or group-specific genes, defined as differentially expressed genes (DEGs) from comparison between the specific cluster to the rest of each cohort, are identified using limma with a threshold of FDR <= 0.05 and fold change >= 1.5; the DEGs from the corresponding clusters within each pair are pooled to define the feature genes for pairwise correlation analysis. Subsequently, a systematic comparison was undertaken between pairs of clusters across all cohorts. We calculated the Pearson correlation coefficient, using the expression changes of cluster-specific feature genes to quantify subtype similarity and reproducibility. In addition, we perform a key quality control step by visualizing the relationship between the feature genes. This process included plotting the log2 fold change (logFC) values of each feature gene on an X-Y plane. In these plots, each feature gene was represented by two distinct logFC values, corresponding to DEG results for different clusters. We assess the positioning of these feature genes (depicted as dots) within the 1st and 3rd quadrants of the plot to confirm the correlation’s robustness. The matched clusters across multiple cohorts are grouped into subtypes (endotypes) if they are reciprocally best hits with high correlation coefficient (Pearson’s *r*). For all three endotypes in both diseases, the *r* values were notably high, exceeding 0.6, indicating a strong correlation and consistent subtype characterization (Fig. S2).

All endotypes are characterized with available cohort clinical data and gene expression-derived cellular/biological pathway information based on GSVA enrichments. In addition, we wanted to test the association between endotypes and both biological pathways and inferred response to therapies while controlling for observable clinical meta-data. We constructed regression models that include endotype labels, disease activity / inflammation status and inferred sex as covariates and evaluated the significance of these features for predicting disease-relevant biology and clinical response.

For the publicly available studies used in the endotyping analysis, the information regarding sex was not always provided by the author. In those cases, sex inference analysis was performed by inspecting the gene expression levels of four genes known to be expressed in a sex-specific manner: XIST, DDX3Y, KDM5D & UTY. The log2 expression values of the genes were plotted for each sample and the difference in expression between the sexes was generally at least 2-fold for each gene. Samples were inferred as “female” when the levels of XIST were high and the levels of DDX3Y, KDM5D & UTY were low. Similarly, samples were inferred as “male” when the opposite was true. In situations where information was missing for one or more of the genes, an inference call was still possible owing to the nature and redundancy of the gene expression patterns.

### IBD gene module compendium

The IBD gene module compendium was assembled to assist in the interpretation of results from transcriptomic analyses and to provide insight into the biological processes intrinsic to patient endotypes. Gene sets derived from public databases (Pathway Interaction Database, Reactome, etc.) as well as from literature were selected, focused on modules describing inferred biology: gene sets describing signaling pathways, biological processes, cell types, and response to stimuli implicated in the pathogenesis of IBD were included to describe distinct biology underlying the endotypes. Also, published gene modules associated with features of disease, such as ulceration and presence of lymphoid aggregates, were included for additional dimension.

To test for enrichment of gene sets across patient subgroups, scores for each gene module were calculated using the GSVA package with default settings 52 Hanzelmann, S., Castelo, R. & Guinney, J. GSVA: gene set variation analysis for microarray and RNA-seq data. *BMC Bioinformatics* **14**, 7 (2013). https://doi.org/10.1186/1471-2105-14-7. Pairwise p-values were computed using the two-sided Wilcoxon test, comparing gene module scores between each pair of endotypes. Additionally, a global p-value was determined using the Kruskal-Wallis test, assessing the overall differences among the three endotypes. To account for multiple testing, the global p-values were adjusted using the Benjamini-Hochberg (BH) or False Discovery Rate (FDR) method, ensuring accurate control of the false discovery rate. This adjustment provided more reliable and robust statistical significance for the gene signatures across the different endotypes.

### Regression models to test the information content of endotypes versus stratification based on endoscopic disease activity and patient inferred sex

We tested whether the grouping of patients into endotypes captures stronger patterns of disease biology (cell types, tissue morphology, cytokine signaling pathways) than just stratifying patients by observed endoscopic disease activity (SES-CD for CD) or inflammation status (MES for UC). Beginning with the CD-related biological features presented in Fig. 2D-F, we first set up a regression that models the patient-level GSVA enrichments using just inferred sex and endoscopic disease activity (SES-CD) as covariates (Table S1). As expected, we found that endoscopic disease activity in CD is strongly associated with most axes of relevant biology. Next, we re-ran the regressions, adding endotype (A vs. C) as an additional covariate (Table S2).

Strikingly, endoscopic disease activity and inferred sex are no longer significant but instead the endotype covariate is strongly associated with disease biology. This suggests that endotypes capture more signal when modeling IBD-relevant biology than disease activity or inferred sex. A similar conclusion holds for the UC cohort (Tables S1 and S2).

### Regression models to assess whether endotypes are predictable from endoscopic disease activity and patient inferred sex

We performed multinomial logistic regression modeling endotype as a function of disease activity and inferred sex yielded only modest predictive performance in both CD and UC (accuracy: 0.59 vs 0.48 and 0.75 vs 0.52, respectively, compared to majority-class baseline). Notably, the model failed to correctly classify any samples as endotype C in either disease.

### Logistic regression test for Infliximab treatment response

We used three logistic regression models to compare the association of Endotype and MES with response to clinical therapies: MES-only, Endotype-only, and combined MES+Endotype. Akaike Information Criterion (AIC) was measured for each model to evaluate model fit while accounting for model complexity. ANOVA was performed to assess the statistical significance of the individual predictors.

### Expression of CD and UC genetic drivers across endotypes

Expression of genetic drivers: we examined the expression overlap between endotypes of GSE112366 for 209 genes that were identified previously as candidate causal genes in genome-wide association studies (GWAS) of CD based on variant annotation, activity-by-contact maps, MR, and colocalization with molecular quantitative trait loci (QTL) 28 Lessard, S. *et al.* Leveraging large-scale multi-omics evidences to identify therapeutic targets from genome-wide association studies. *BMC Genomics* **25**, 1111 (2024). https://doi.org/10.1186/s12864-024-10971-2. For each gene implicated, we assessed expression level differences across endotype pairs using the Wilcoxon rank-sum test and employed the Kruskal-Wallis test as a non-parametric analog to ANOVA for calculating global p-values. Following this, we applied the False Discovery Rate (FDR) correction to adjust these global p-values for multiple testing. Utilizing the adjusted p-values, we identified two distinct subsets of CD genetic drivers based on: 1) adjusted global p-values < 0.05, 2) pairwise p-values among endotypes < 0.05, and 3) a consistent trend in median expression across endotypes, either *Epithelial-intact* > *Inflammatory* > *High Fibro-inflammatory or Epithelial-intact* < *Inflammatory* < *High Fibro-inflammatory*. For each identified trend, we generated heatmaps to visually depict the expression levels of the selected CD genetic drivers in relation to the endotypes (Fig. S4, Fig. S5), offering insights into their potential biological significance. In UC, we applied the same framework to 274 candidate causal genes in GSE59071 to assess expression patterns of genetic drivers across endotypes.

### UC and CD endotype classifiers on baseline patient tissue transcriptomics data

To derive and validate baseline endotype classifiers, we utilized two of the largest publicly available cohorts: 97 ulcerative colitis (UC) samples from GSE59071 and 139 Crohn’s disease (CD) samples from GSE112366 (Table 1). All mucosal biopsies were collected at baseline—colonic for UC and ileal for CD—and separate Elastic-Net models were trained on each disease cohort. The feature search space comprised the 2,000 (UC) or 500 (CD) most variably expressed genes. We optimized each disease endotype classifier using a leave-one-out, nested cross-validation approach, incorporating a grid search to tune the Elastic-Net hyperparameters alpha and lambda. Feature weights from the optimized models were used to build finalized Elastic-Net classifiers, which were then applied to the validation cohorts. Independent validation was performed on the second-largest cohorts—73 UC samples from GSE72819 and 67 CD samples from GSE75214 (Table 1)—with model performance assessed by overall accuracy and endotype-specific sensitivity, specificity, and positive predictive value (PPV). All analyses were conducted in R/RStudio using the caret package.

The Elastic-Net classifiers demonstrated robust performance across both disease cohorts. In ulcerative colitis, overall accuracy was 94% in training (82% in the independent test), with endotype-specific sensitivity of 88–96% (75–89% in test), specificity of 91–99% (79–96%), PPVs of 92–97% (79–90%), and NPVs of 96–98% (88–95%) In Crohn’s disease, accuracy was 88% in training (93% in test), sensitivity 67–95% (81–100% in test), specificity 89–98% (89–98%), PPVs 82–94% (89–100%), and NPVs 93–96% (89–100%). Full performance metrics are provided in Supplementary Table S7.

### Preprocessing and analysis of single-cell RNA sequencing data

Single-cell RNAseq data generated from endoscopic biopsies were taken from inflamed or uninflamed tissue at variable points in participant disease trajectory and treatment journey 30

Krzak, M. *et al.* Single-cell RNA sequencing of terminal ileal biopsies identifies signatures of Crohn’s disease pathogenesis. *Nat Genet* **58**, 1610-1619 (2026). https://doi.org/10.1038/s41588-026-02634-7.

The version of the dataset analyzed in our manuscript was accessed prior to its final publication and thus may differ from the publicly deposited dataset.

*Single-cell RNA sequencing data preprocessing.* A Sanofi internal pipeline, CellBridge 53 Nouri, N., Kurlovs, A. H., Gaglia, G., de Rinaldis, E. & Savova, V. Scaling up single-cell RNA-seq data analysis with CellBridge workflow. *Bioinformatics* **39**, btad760 (2023). https://doi.org/10.1093/bioinformatics/btad760, was used to perform pre-processing from HDF5 format to a packaged Seurat object for the OTAR2057 dataset. CellBridge, in brief, translates and packages HDF5 files into R-based Seurat object and performs QC thresholding (minimum UMI = 750, percent.mt < 20, nFeature_RNA > 250), a log normalization of count data (LogNormalize function with a scaling factor of 1e+06), FindVariableFeatures (nfeatures=2000), RunUMAP (dims = 1:30, res=0.7, k=20), and Harmony (by sample). Automated celltype calling was performed by signacX 54 Nouri, N., Gaglia, G., Kurlovs, A. H., de Rinaldis, E. & Savova, V. A marker gene-based method for identifying the cell-type of origin from single-cell RNA sequencing data. *MethodsX* **10**, 102196 (2023). https://doi.org/10.1016/j.mex.2023.102196, a machine-learning classification algorithm. Doublets were identified via scrublet 55

Wolock, S. L., Lopez, R. & Klein, A. M. Scrublet: Computational Identification of Cell Doublets in Single-Cell Transcriptomic Data. *Cell Syst* **8**, 281-291 e289 (2019). https://doi.org/10.1016/j.cels.2018.11.005 and excluded from downstream comparative analyses. To perform CAFÉ analyses, which required sample-level transcriptomic data, we pseudobulked raw counts by sample using Seurat’s AggregateExpression function.

*Analysis Pipeline.* Primary data visualization pipelines in R were run under the R 4.4.1 environment. UMAP, Dotplots were plotted using native Seurat (5.2.0) functions. Cell type proportion comparisons were visualized using the ggboxplot function in the ggpubr (0.5.0) package and significance comparisons were performed using an unpaired Mann-Whitney for each cell type. For differential expression analyses between conditions, a custom wrapper function using edgeR (3.38.4)/limma (3.52.4) was created. In brief, this function performs pseudobulk aggregation using the function AggregateExpression on a Seurat object’s raw count data, per condition_cellstate. Then, we created a pairwise design and contrast matrix and the equation ∼0+comparisoncellstates with no input covariates into the analyses. A standard recommended pipeline for creating a negative binomial generalized linear model with F-test using filterByExpr, calNormFactors, estimateDisp, and glmQLFit was then called and individual glmQLFTests were run in parallel using foreach (1.5.2) and doParallel (1.0.17) packages. Differential expression results were visualized using the EnhancedVolcano (1.14.0) package and Gene Set Enrichment Analysis was performed on a targeted list of genesets using a custom wrapper function which uses bioMart (2.52.0) and org.Hs.eg.db, GSEA function and Gene Ontology: Biological Process using the gseGO functions within the ClusterProfiler (4.4.4) package. Gseaplot2 was used to visualize the enrichment plots and rank was calculated by sign(logFC) * -log10(PValue) based on edgeR standard outputs.

*Differential Subset Abundance*. To identify differentially abundant cell subsets and states between endotypes, we employed the MiloR package 36 Dann, E., Henderson, N. C., Teichmann, S. A., Morgan, M. D. & Marioni, J. C. Differential abundance testing on single-cell data using k-nearest neighbor graphs. *Nat Biotechnol* **40**, 245-253 (2022). https://doi.org/10.1038/s41587-021-01033-z. MiloR is a label-free algorithm that detects cellular neighborhoods and assess differences in their abundances between groups. We followed the instructions on the vignette “Milo example on mouse gastrulation dataset” to construct our milo object, KNN graph, define representative neighborhoods, and plot our beeswarm plots and find markers of differentially abundant populations and neighborhood groupings. After identifying 22 differentially abundant neighborhood groups between the *High Fibro-inflammatory* and *Epithelial-intact* endotypes, we mapped these groups to the cell type labels in our data. Many groups mapped 1-to-1 with cell type labels, but a fraction of groups including IgG+ plasma cells and cycling lymphocytes represented subsets or states of cells obscured by our cell type calling annotation. For these groups, we further validated differential abundance using an unpaired Mann-Whitney test.

### SPARC IBD cohort: sample selection and endotype assignment

To assign patients from the SPARC IBD real-world cohort to endotypes, validated disease-specific transcriptomic classifiers were applied to bulk RNA-sequencing profiles from colonic (UC) or ileal (CD) biopsy samples. Sample inclusion was based on macroscopic biopsy appearance (inflamed vs. non-inflamed), tissue and biopsy location, exclusion of post-colectomy or J-pouch samples, and pre-specified prioritization rules when multiple samples per patient were available. For analyses of endotype association with response to advanced therapy, additional treatment-related inclusion criteria were applied: patients were required to be on monotherapy without concurrent steroid use, and biopsy sampling was required to fall within a pre-specified time window following treatment initiation, consistent with treat-to-target principles (STRIDE-II reference). Among patients meeting these criteria, remission was defined using endoscopic scores assessed at the time of biopsy. For UC patients, remission was defined as MES = 0. For CD, remission was defined as SES-CD ≤ 2, consistent with established thresholds (reference); this threshold was selected to maintain adequate sample size in the remission group, such that patients with SES-CD scores of 1–2, indicating very mild or absent mucosal changes, were included in the remission category. Samples for which macroscopic biopsy appearance was discordant with endoscopic remission status (e.g., a locally inflamed biopsy from a patient otherwise classified as in remission) were excluded.

### AI-derived histopathology analysis of SPARC UC patients

We leveraged paired RNA-sequencing profiles and whole-slide H&E-stained images from inflamed sigmoid colon biopsies of 115 UC patients form the SPARC IBD cohort for digital histopathology analyses. Samples were collected at each patient’s earliest available time point, and all samples exhibited macroscopic inflammation and non-remission by MES. H&E slides were analyzed with the PathAI IBDExplore platform (version 1.3) to extract quantitative histopathology features spatially characterizing the inflammatory microenvironment. To identify histopathological features exhibiting consistent monotonic trends across molecular endotypes, we applied the Jonckheere–Terpstra (JT) trend test with false discovery rate (FDR) correction; directionality was confirmed using median feature values across endotype groups.

To assess association between endotypes and treatment response, we used a one-sided Cochran-Armitage test to evaluate whether the proportion of responders showed a significant monotonic trend across ordinal endotypes. The association between UC endotypes and response to infliximab and vedolizumab was assessed using GSE73661 and GSE23597; GSE112366 was used for CD endotype association with ustekinumab response. Findings were validated in the independent real-world SPARC IBD cohort.

### Data acquisition and statistical analysis of AI-derived histopathology features across molecular endotypes in ulcerative colitis

We leveraged paired transcriptomic and histopathology data from the real-world, prospective SPARC IBD cohort within IBD Plexus, obtaining 115 matched RNA-sequencing profiles and whole-slide hematoxylin and eosin (H&E) images from inflamed sigmoid colon biopsies collected at each patient’s earliest available time point. All samples exhibited macroscopic inflammation and non-remission by Mayo endoscopic subscore (MES). Molecular endotypes were assigned using a transcriptomic classifier developed in ulcerative colitis, while paired H&E slides were analyzed with the AI-powered PathAI IBD Explore platform (version 1.3) to extract quantitative histopathology features that spatially characterize the inflammatory microenvironment.

To identify histopathological or molecular features exhibiting consistent monotonic trends across molecular endotypes, we applied the Jonckheere–Terpstra (JT) trend test with false discovery rate (FDR) correction. Directionality of monotonic change was confirmed using median feature values across endotype groups. Histopathology features demonstrating increasing (n = 83) or decreasing (n = 49) trends from the *Epithelial-intact* to *Inflammatory* to *High Fibro-inflammatory* states are reported in Supplementary Table S6.

### Cochran-Armitage trend test to assess association between endotypes and treatment response

We used one-sided Cochran-Armitage test to assess whether the proportion of responders showed a significant monotonic trend across ordinal endotypes. The association between UC endotypes and treatment response to infliximab/vedolizumab was assessed using GSE73661 and GSE23597. GSE112366 was used to evaluate the association between CD endotypes and ustekinumab treatment response. Findings were further validated in the independent real world SPARC IBD cohort.

## Data availability

No new data was generated for this study. Data used: Gene expression profiling data from patients of multiple published study cohorts were used as discovery cohorts; 2 in CD (GSE75214, GSE112366) and 2 in UC (GSE59071, GSE72819). Two additional UC cohorts (GSE73661, GSE23597) were used for association of endotype with response to infliximab and vedolizumab. Transcriptomic and histopathology data from real-world, prospective SPARC cohort from IBD PLEXUS was used for validation of endotypes and association with histopathology features. Single cell RNASeq data was used from Open Targets OTAR2057 dataset

## Acknowledgements

We thank colleagues from Crohn’s & Colitis Foundation and CytoReason for defining the clinical criteria to help define ‘Remission’ in UC and CD patients. We would like to thank Dr. Annie Kruger for her help with clinical hypotheses in the manuscript

## Supplementary Materials

**Figure S1:**
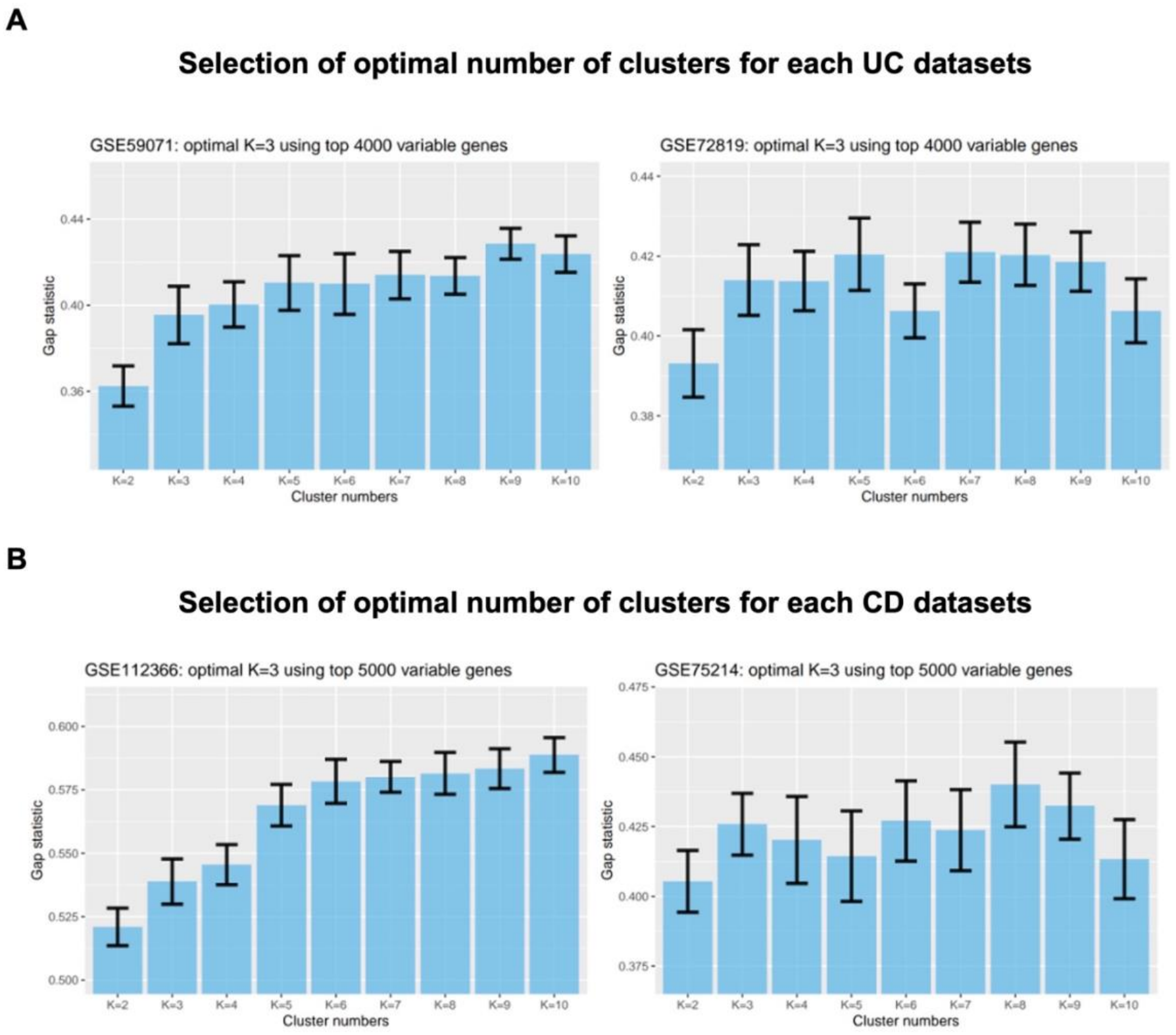
Selection of optimal number of clusters for each UC and CD dataset based on the gap statistic.

**Figure S2:**
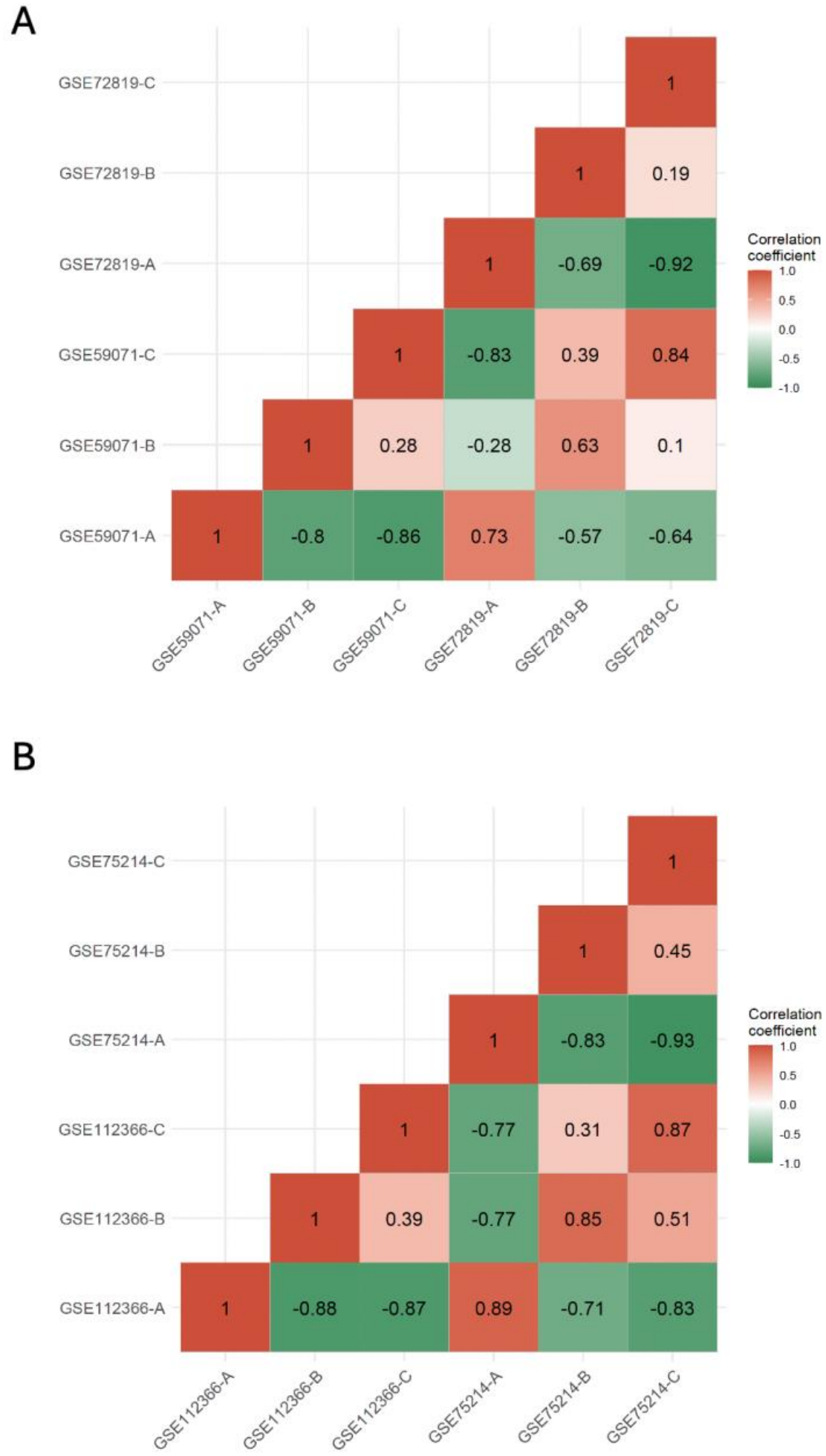
Strength of the pairwise correlation between UC and CD clusters.

**Figure S3a:**
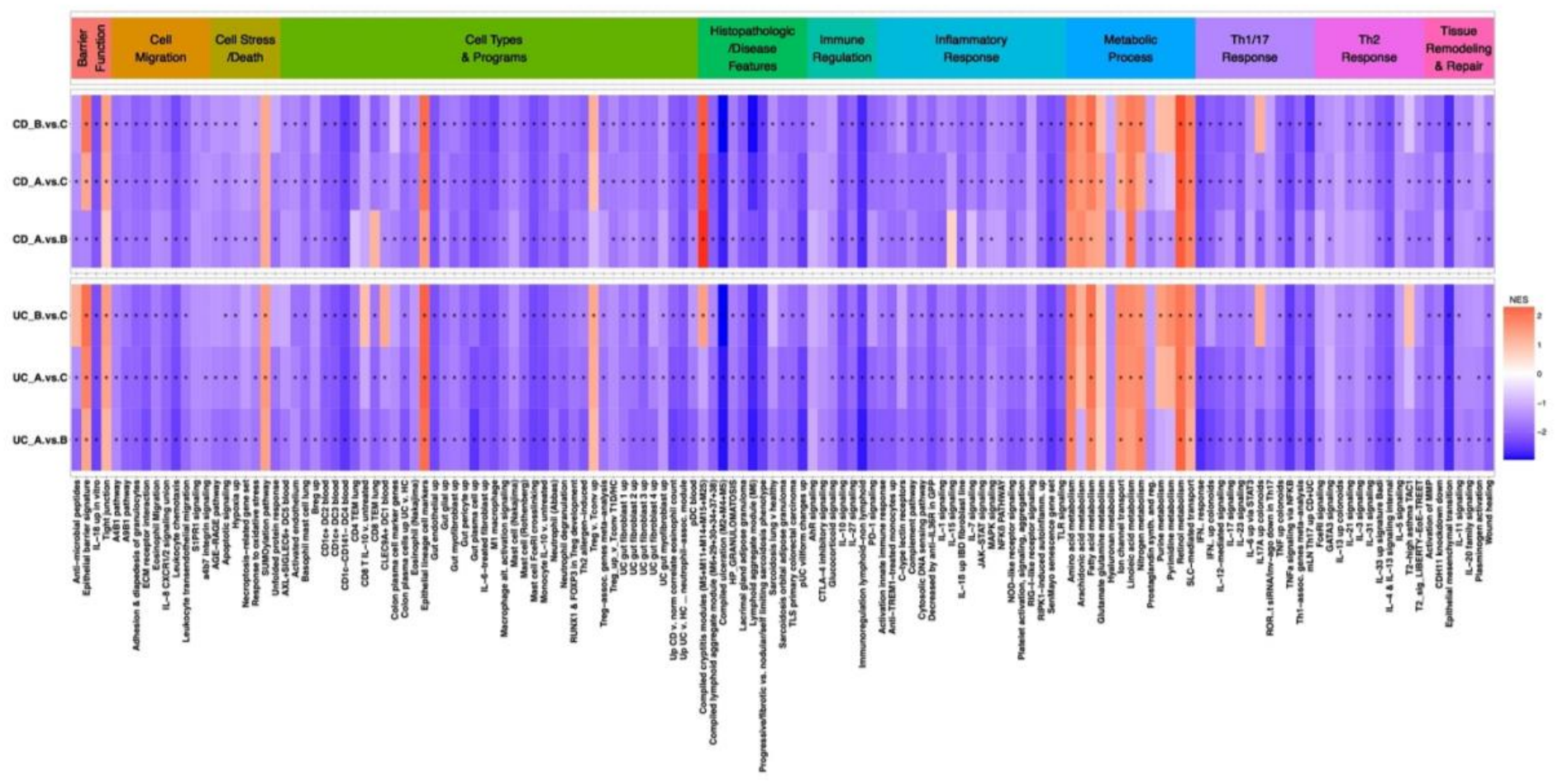
High-level biology characterization using the IBD gene module compendium: enrichment of gene modules for between-endotype DEGs. A meta-analysis of differentially expressed genes (DEGs) was performed for all pairs of endotypes (A vs. B, B vs. C, A vs. C) in both UC and CD. This resulted in a total of 6 meta-analyses (3 for UC and 3 for CD). The overlap between each set of DEGs and the IBD-relevant gene modules was tested for statistical significance. Strong increasing trends (A < B < C) were identified for immune-related activity and decreasing trends (A > B > C) were found for metabolic processes.

**Figure S3b:**
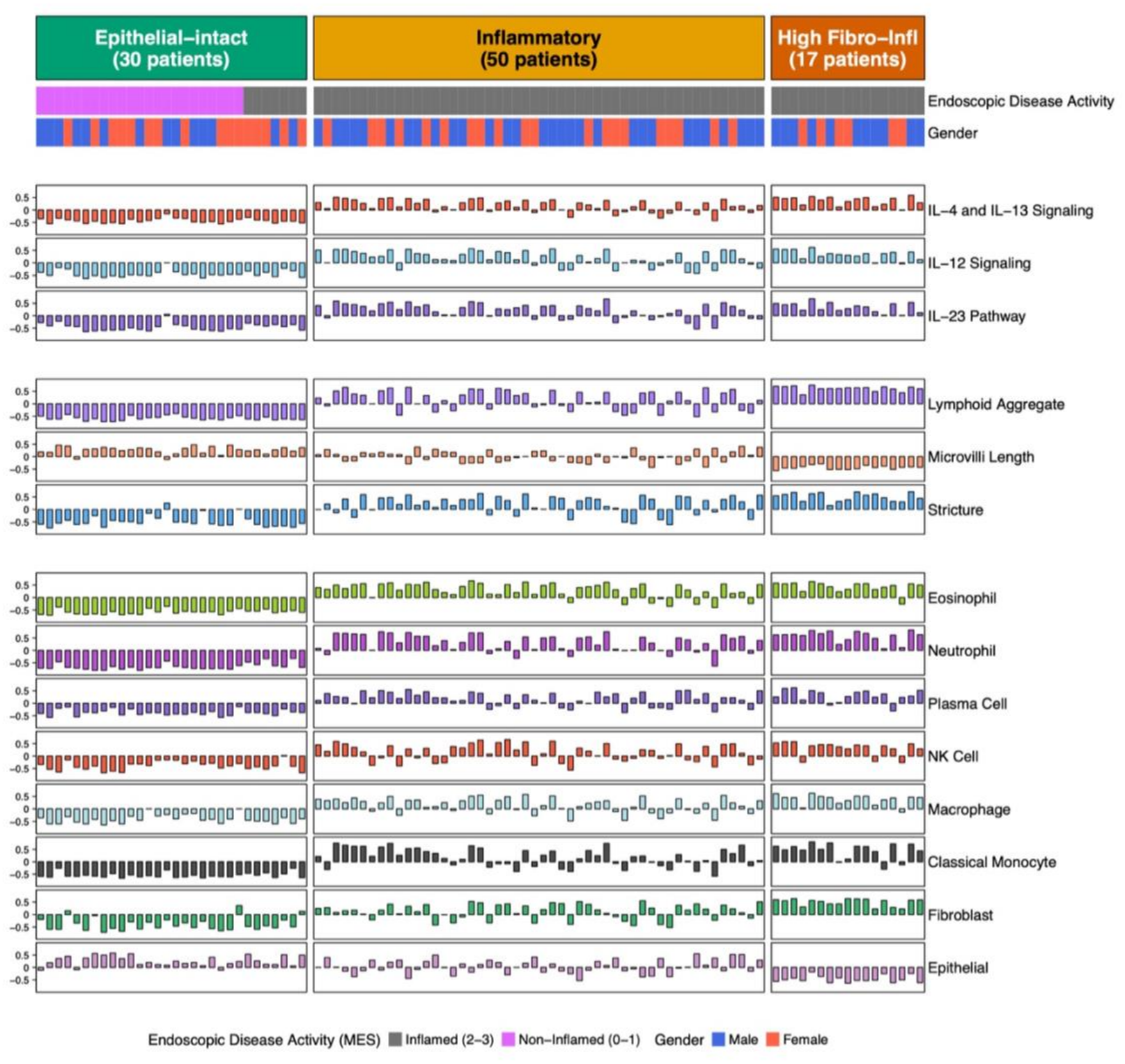
Biology characterization of the largest UC dataset used for endotyping (GSE59071).

**Figure S4:**
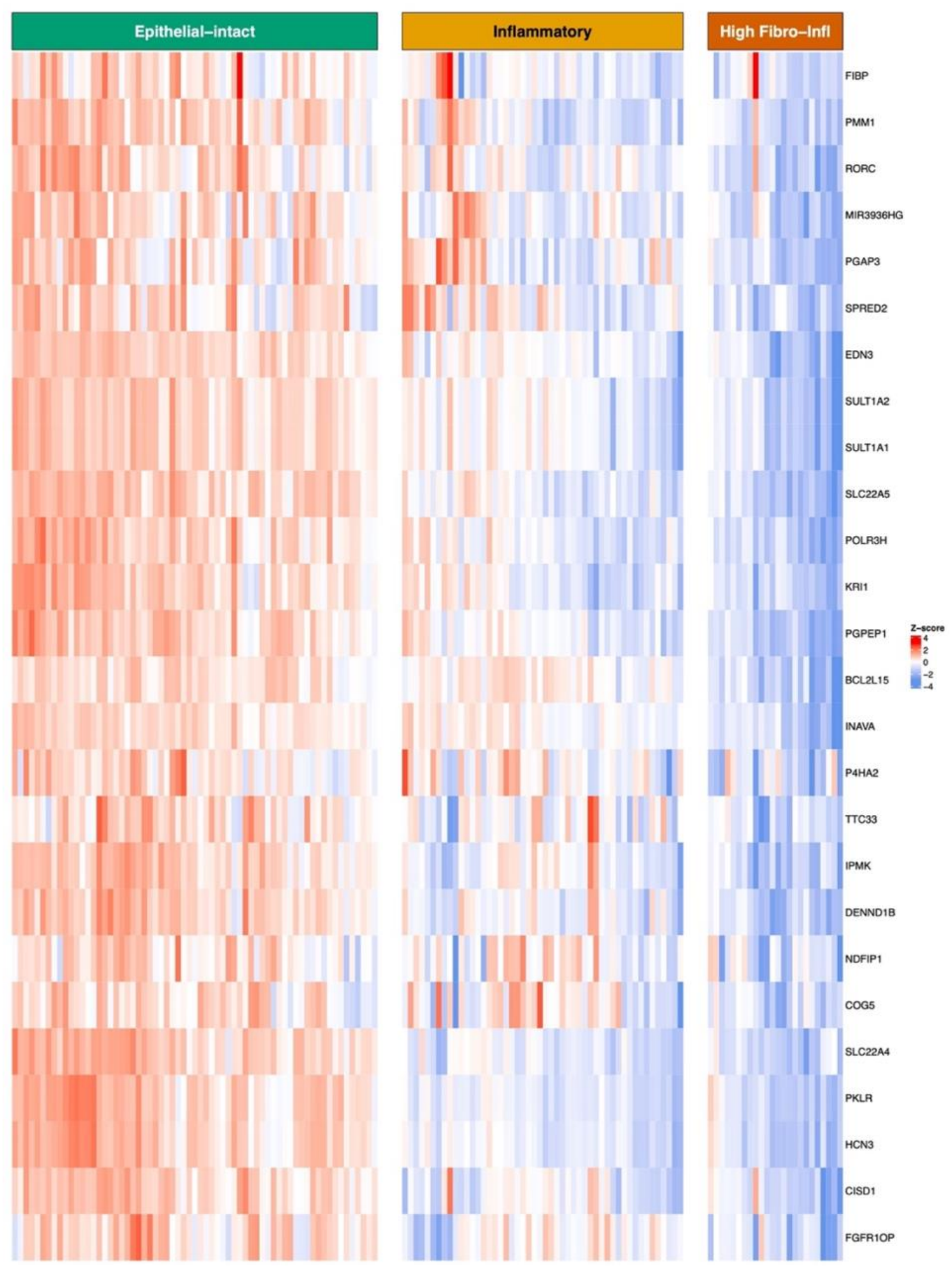
Genetic drivers for CD that are differentially expressed across CD endotypes (*Epithelial-intact* > *Inflammatory* > *High Fibro-inflammatory*). For each gene we assessed expression level differences across endotype pairs (UNITI-2 & IM-UNITI data) using the Wilcoxon rank-sum test and employed the Kruskal-Wallis test as a non-parametric analog to ANOVA for calculating global p-values. Expression patterns were evaluated based on adjusted global p-values < 0.05, pairwise p-values among endotypes < 0.05, and a consistent trend in median expression across endotypes.

**Figure S5:**
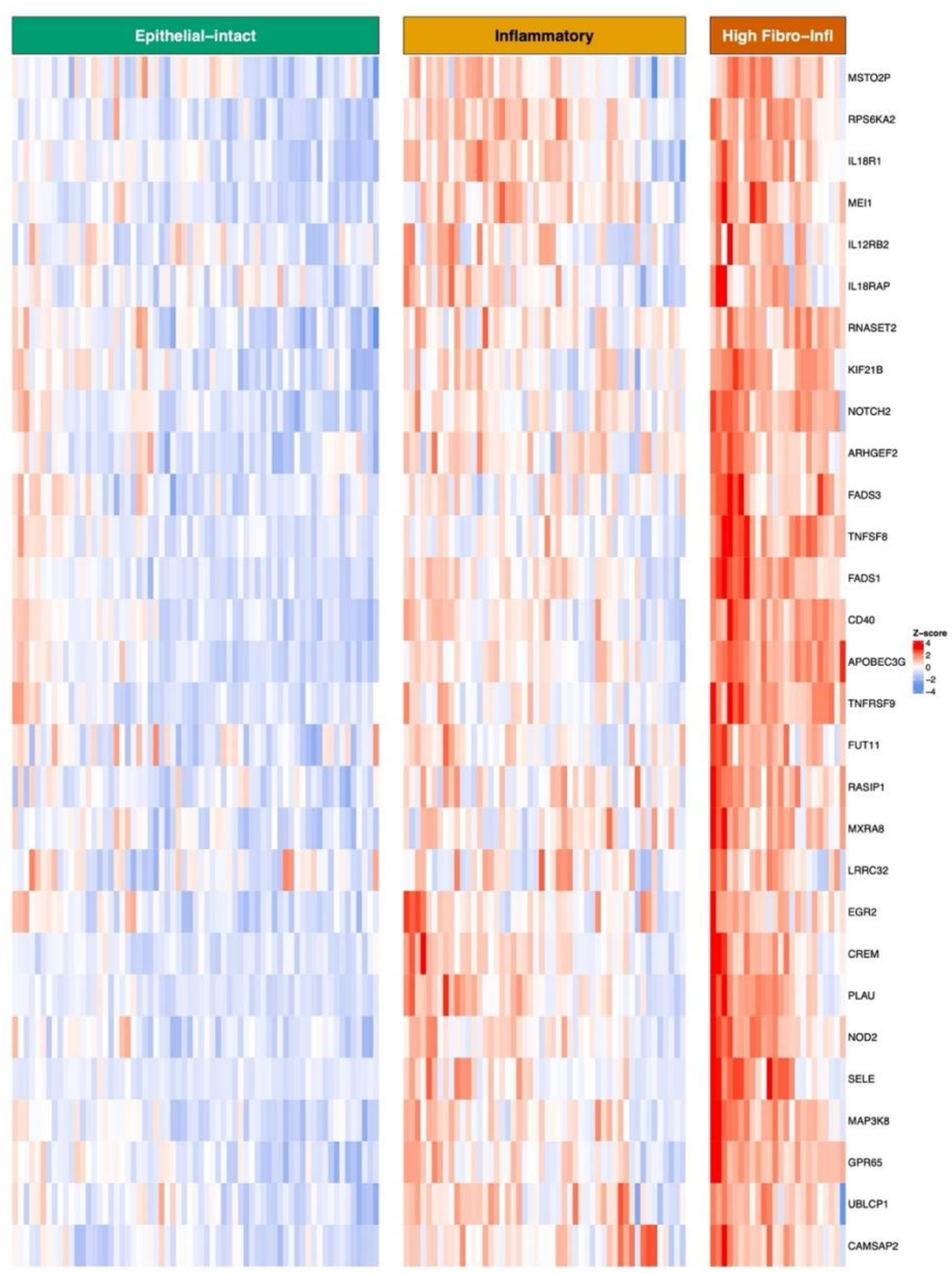
Genetic drivers for CD that are differentially expressed across CD endotypes (*Epithelial-intact* < *Inflammatory* < *High Fibro-inflammatory*). For each gene we assessed expression level differences across endotype pairs (UNITI-2 & IM-UNITI data) using the Wilcoxon rank-sum test and employed the Kruskal-Wallis test as a non-parametric analog to ANOVA for calculating global p-values. Expression patterns were evaluated based on adjusted global p-values < 0.05, pairwise p-values among endotypes < 0.05, and a consistent trend in median expression across endotypes.

**Figure S6:**
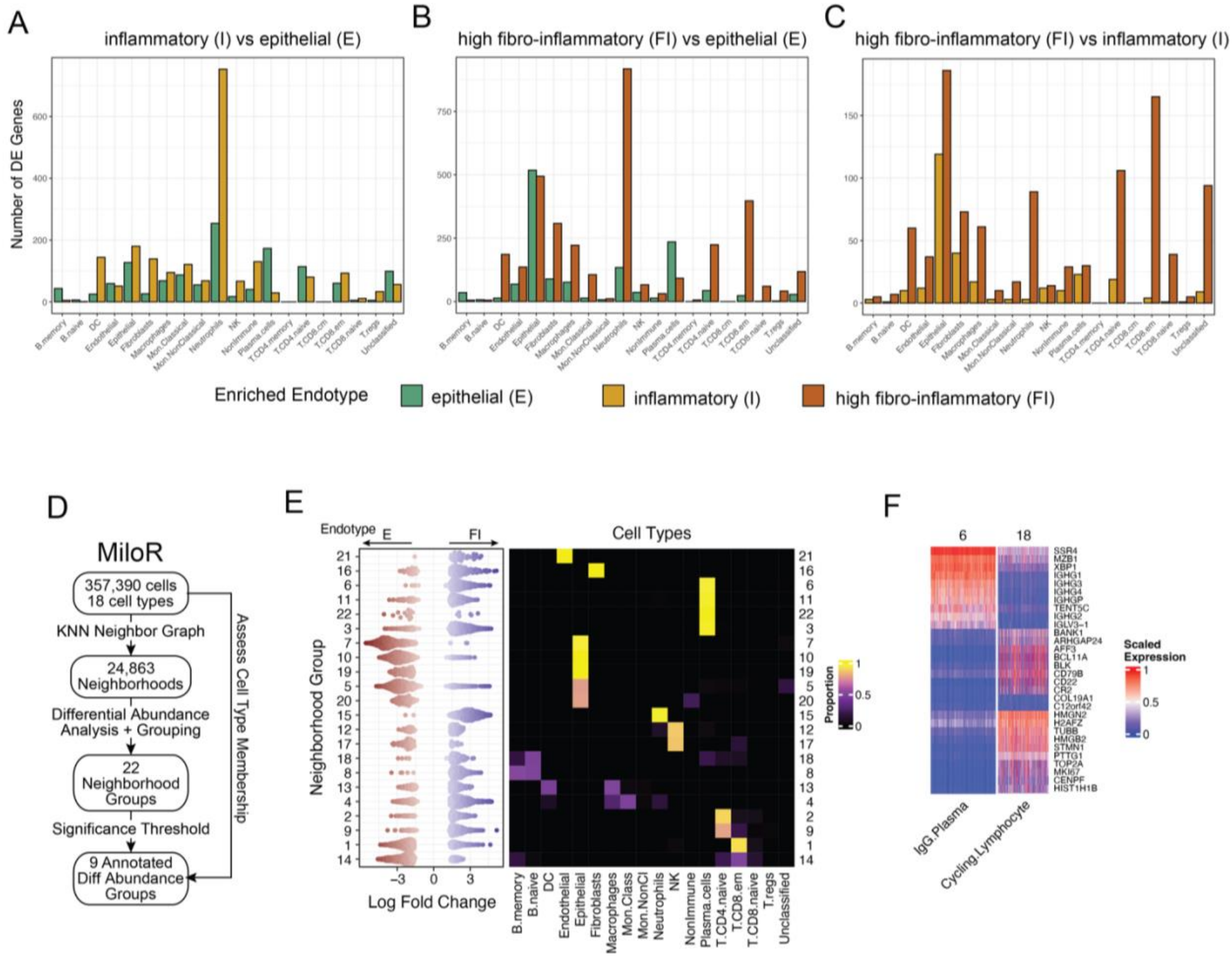
Differentially expressed between endotypes by cell type. (A-C) Number of significantly differentially expressed genes per cell type comparing endotypes (A) Inflammatory vs Epithelial-intact, (B) High Fibro-Inflammatory vs Epithelial-intact, and (C) High Fibro-Inflammatory vs Inflammatory; p < 0.01 & |logFC| ≥ 1. (D) Overview of the MiloR pipeline used to identify differentially abundant (DA) subsets between endotypes. (E) Left: Beeswarmplot highlighting neighborhoods which are significantly differentially abundant (FDR < 0.1) between endotypes High Fibro-Inflammatory (enriched in blue) and Epithelial-intact (enriched in red). *Right: heatmap depicting the contribution of each cell type to the cells in each neighborhood group; each row sums to 1. (F) Heatmap of differentially expressed genes in neighborhoods belonging to each of the subsets highlighted in* ***Fig 3D****. ≤ 500 neighborhoods depicted per subset*.

**Figure S7:**
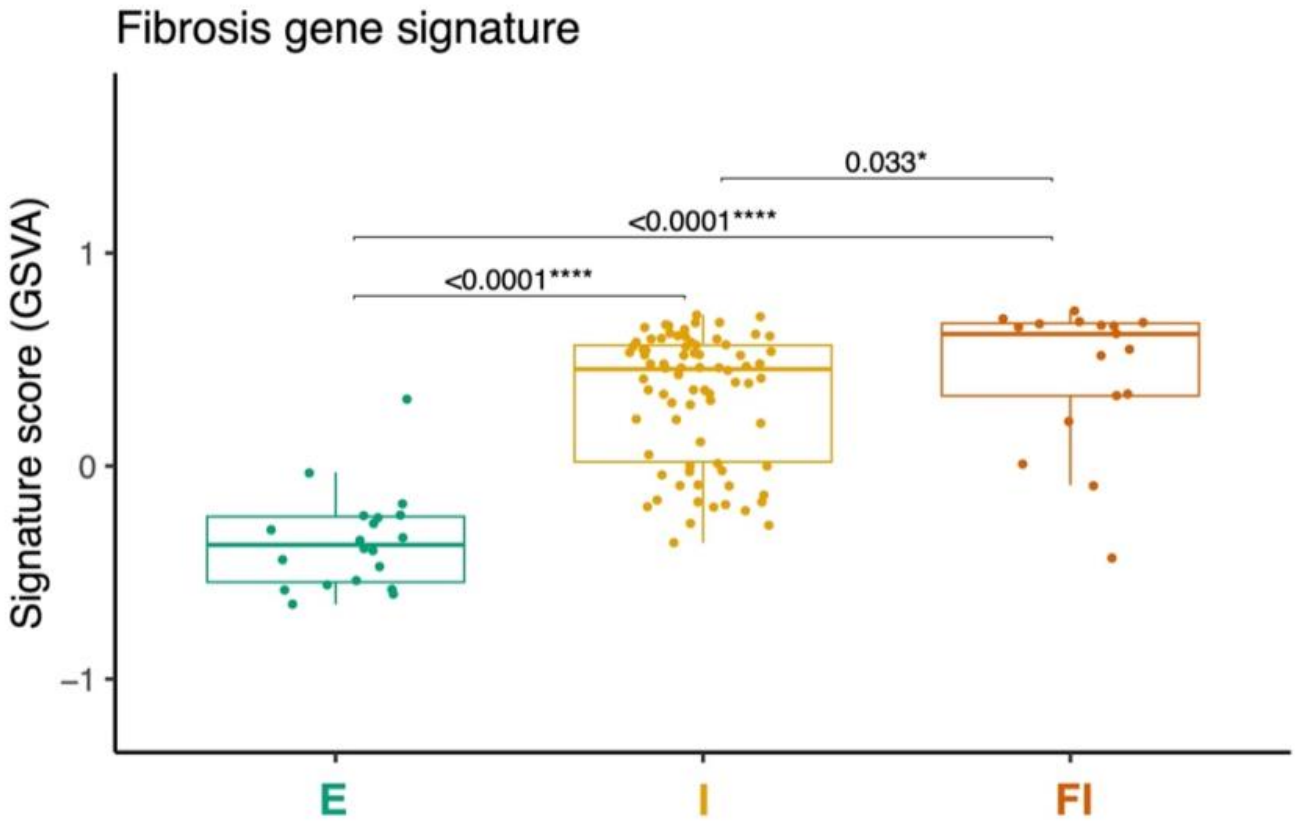
GSVA-derived fibrosis gene signature scores by molecular endotype. GSVA-derived fibrosis signature scores are shown for Epithelial-intact (E), Inflammatory (I), and High Fibro-inflammatory (FI) endotypes. The High Fibro-inflammatory endotype exhibits the highest fibrosis activity, with a gradient from High Fibro-inflammatory to Inflammatory and then to Epithelial-intact. Statistical significance was assessed using FDR-adjusted, two-sided pairwise Wilcoxon tests; adjusted p-values are indicated.

**Figure S8:**
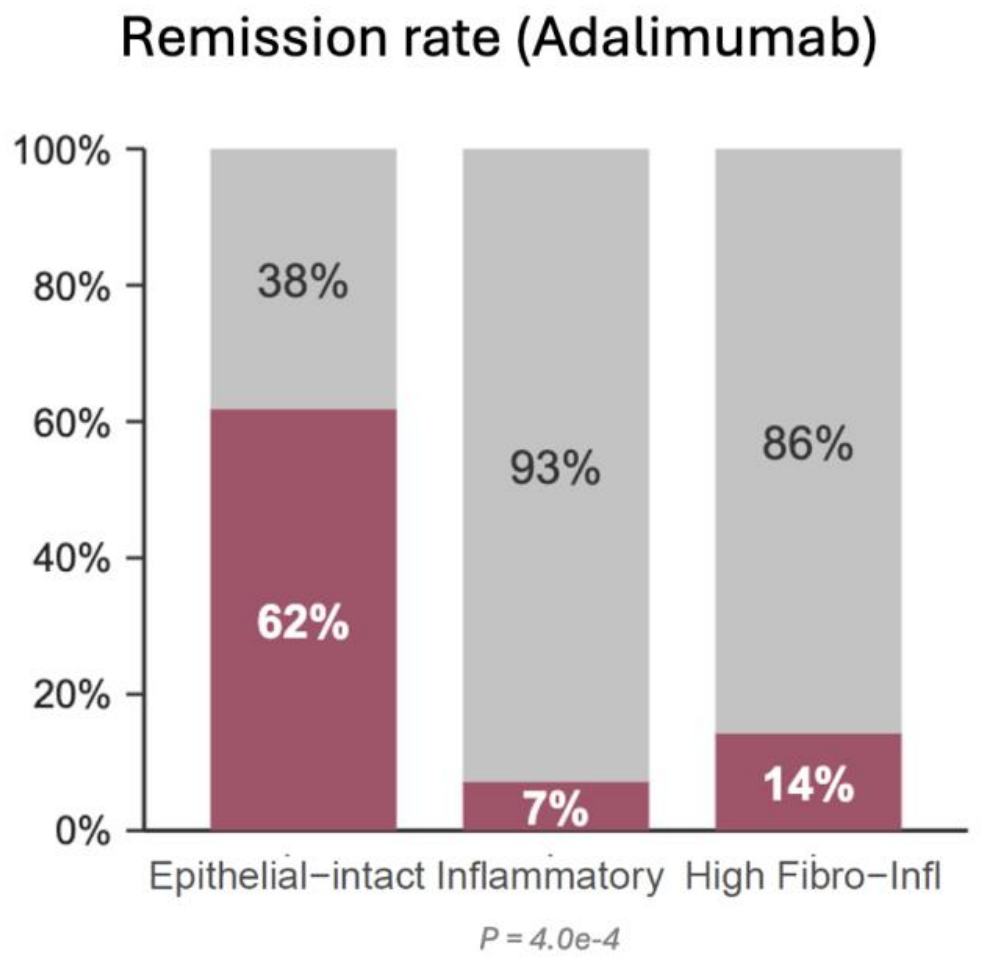
Correlation between CD endotypes and response to adalimumab (anti-TNF). Ratios of actual observed remitters to non-remitters across CD endotypes for adalimumab (anti-TNF) treatment in the SPARC-IBD cohort. P-value from Cochran-Armitage trend test.

**Figure S9:**
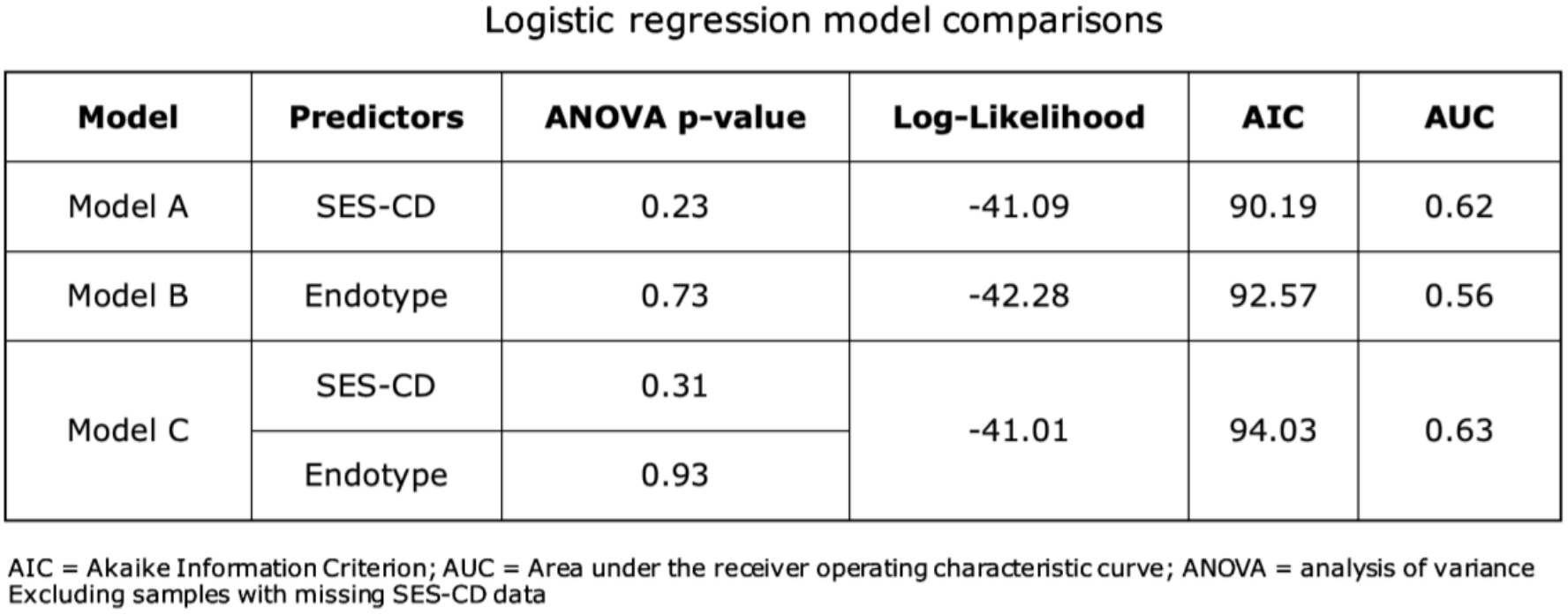
Comparisons of model-fit and discrimination for observed ustekinumab treatment response in CD patients (GSE112366) across SES-CD-alone, Endotype-alone, and Endotype+SES-CD logistic regression models. AIC, Akaike Information Criterion. AUC, area under the receiver operating characteristic curve. ANOVA, analysis of variance

**Supplementary Table 1:** Summary of IBD cohorts used in this study. Each row describes a dataset contributing to endotype discovery, classifier validation, or treatment-response analyses. For each cohort, the table provides the figures in which the data appear, along with dataset information: disease, tissue, sample size, platform, available clinical data, and — where applicable — GEO accession number, treatment, response/remission definition.

| **Study or Trial and Platform** | **NCBI GEO accession** | **Disease** | **Tissue** | **# of baseline samples** | **Platform** | **Available clinical data, anti-TNF treatment history (sample n)** | **Drug (if applicable)** | **Response/Remission definition** | **Figures including these data** |
|---|---|---|---|---|---|---|---|---|---|
| **UZ/KU Leuven study** | GSE59071 | UC | colon | 97 | microarray | Endoscopic disease activity: active (74) and inactive (23) (Based on MES, 2-3: active, 0-1: inactive) | N/A | N/A | Fig.1B&C, Fig.2A&B<br>Table S1-2, S4, S7<br>Fig.S1A, Fig.S2A, Fig.S3 |
| **EUCALYPTUS** | GSE72819 | UC | colon | 73 | RNAseq | Moderately-to-severely active. Anti-TNF treatment history: prior anti-TNF (46) and naïve (27) | N/A | N/A (baseline samples used, response to etrolizumab was assessed but not used in manuscript) | Fig.1B, Fig.2A<br>Fig.S1A, Fig.S2A, Fig.S3, Table S7 |
| **UNITI-2** | GSE112366 | CD | ileum | 139 | microarray | Endoscopic disease activity for n= 99: Remission/Inactive (34), Mild (40), Moderate (25)<br>Based on SES-CD, 0-2: Remission/Inactive, 3-6: Mild, 7-15: Moderate | ustekinumab | Clinical response: Crohn's Disease Activity Index (CDAI) decrease of 100 points, or a value lower than 150 | Fig.1B&C, Fig.2, Fig.5B<br>Table S1-2, S3, S7<br>Fig.S1B, Fig.S2B, Fig.S3, Fig.S4, Fig.S5, Fig.S9 |
| **UZ/KU Leuven study** | GSE75214 | CD | ileum | 67 | microarray | Endoscopic disease activity: active (51) and inactive (16), based on endoscopic findings: the presence of ulcers for patients with CD) | N/A | N/A | Fig.1B, Fig.2A<br>Fig.S1B, Fig.S2B, Fig.S3<br>Table S7 |
| ACT I | GSE23597 | UC | colon | 43 | microarray | Moderately-to-severely active UC, as defined by Total Mayo score of 6 to 12 | infliximab | Clinical response at W8: decrease from baseline in total Mayo score of at least 3 points and at least 30% with an accompanything decrease in subscore for rectal bleeding of at least 1 point, or absolute subscore 0 or 1. | Fig.5A, Fig.S3 |
| UZ/KU Leuven study | GSE73661 | UC | colon | 23 | microarray | Endoscopic disease activity:<br>moderate (4) and severe (19)<br>(Based on MES, 2: moderate, 3: severe) | infliximab | Endoscopic mucosal healing (MES 0 or 1) at W4-6 | Fig.5A&E, Fig.S3 |
| GEMINI I | GSE73661 | UC | colon | 41 | microarray | Endoscopic disease activity:<br>moderate (16) and severe (25)<br>(Based on MES, 2: moderate, 3: severe) | vedolizumab | Endoscopic mucosal healing (MES 0 or 1) assessed at W6 | Fig.5A, Fig.S3 |
| SPARC UC | N/A | UC | colon | 198 | RNAseq | Real world patients | infliximab (n=41), vedolizumab (n=35) | Remission: MES = 0 | Fig.5C, Fig.S7, Table S6 |
| SPARC CD | N/A | CD | ileum | 271 | RNAseq | Real world patients | ustekinumab (n=69), adalimumab (n=55) | Remission: SES-CD ≤ 2 | Fig.5D, Fig.S8 |

**Table S2(A):** Regressions modeling IBD-relevant biology using two covariates (inferred sex and inflammation or endoscopic disease activity). Twelve independent regressions were run, one for each table row. Inflammation and disease activity are highly associated with IBD-relevant biological processes.

|  | **UC: GSE59071** |  | **CD: GSE112366** |  |
| **Signature scores (GSVA)** | **Inferred Sex** | **Inflammation** | **Inferred Sex** | **Disease Activity (SES-CD)** |
|---|---|---|---|---|
| Eosinophil-associated genes | **0.22 (*P* = 3.3e-02)** | **0.73 (*P* = 4.1e-09)** | 0.13 (*P* = 1.5e-01) | **0.44 (*P* = 1.4e-03)** |
| Neutrophil-associated genes | **0.24 (*P* = 3.3e-02)** | **0.94 (*P* = 8.6e-11)** | 0.18 (*P* = 1.5e-01) | **0.53 (*P* = 3.9e-03)** |
| Plasma cell genes | 0.15 (*P* = 7.1e-02) | **0.48 (*P* = 4.4e-07)** | 0.1 (*P* = 1.5e-01) | **0.31 (*P* = 2.5e-03)** |
| NK cell | **0.19 (*P* = 4e-02)** | **0.48 (*P* = 4.6e-06)** | 0.1 (*P* = 2.7e-01) | **0.32 (*P* = 1.9e-02)** |
| Macrophage | 0.12 (*P* = 2.1e-01) | **0.52 (*P* = 3.6e-06)** | 0.11 (*P* = 1.8e-01) | **0.32 (*P* = 6.6e-03)** |
| Classical monocyte | **0.25 (*P* = 2.2e-02)** | **0.72 (*P* = 1.5e-08)** | 0.15 (*P* = 1.2e-01) | **0.49 (*P* = 9e-04)** |
| Fibroblast | 0.08 (*P* = 4.6e-01) | **0.64 (*P* = 5.4e-07)** | 0.09 (*P* = 3.3e-01) | **0.41 (*P* = 3.9e-03)** |
| Epithelial | **-0.18 (*P* = 4.6e-02)** | **-0.49 (*P* = 2.1e-06)** | 0.02 (*P* = 7.8e-01) | **-0.31 (*P* = 6.9e-03)** |
| Lymphoid aggregate | 0.22 (*P* = 7.8e-02) | **0.82 (*P* = 1.5e-08)** | 0.14 (*P* = 2.7e-01) | **0.45 (*P* = 1.8e-02)** |
| IL-4 and IL-13 signaling | 0.17 (*P* = 4.3e-02) | **0.56 (*P* = 3.2e-08)** | 0.08 (*P* = 2.9e-01) | **0.36 (*P* = 1.9e-03)** |
| IL-12 signaling | 0.17 (*P* = 4.4e-02) | **0.56 (*P* = 2.9e-08)** | 0.08 (*P* = 3.4e-01) | **0.29 (*P* = 2.2e-02)** |
| IL-23 pathway | 0.22 (*P* = 1.1e-02) | **0.59 (*P* = 4.4e-09)** | 0.09 (*P* = 2.9e-01) | **0.42 (*P* = 1.6e-03)** |

**Table S2(B):**
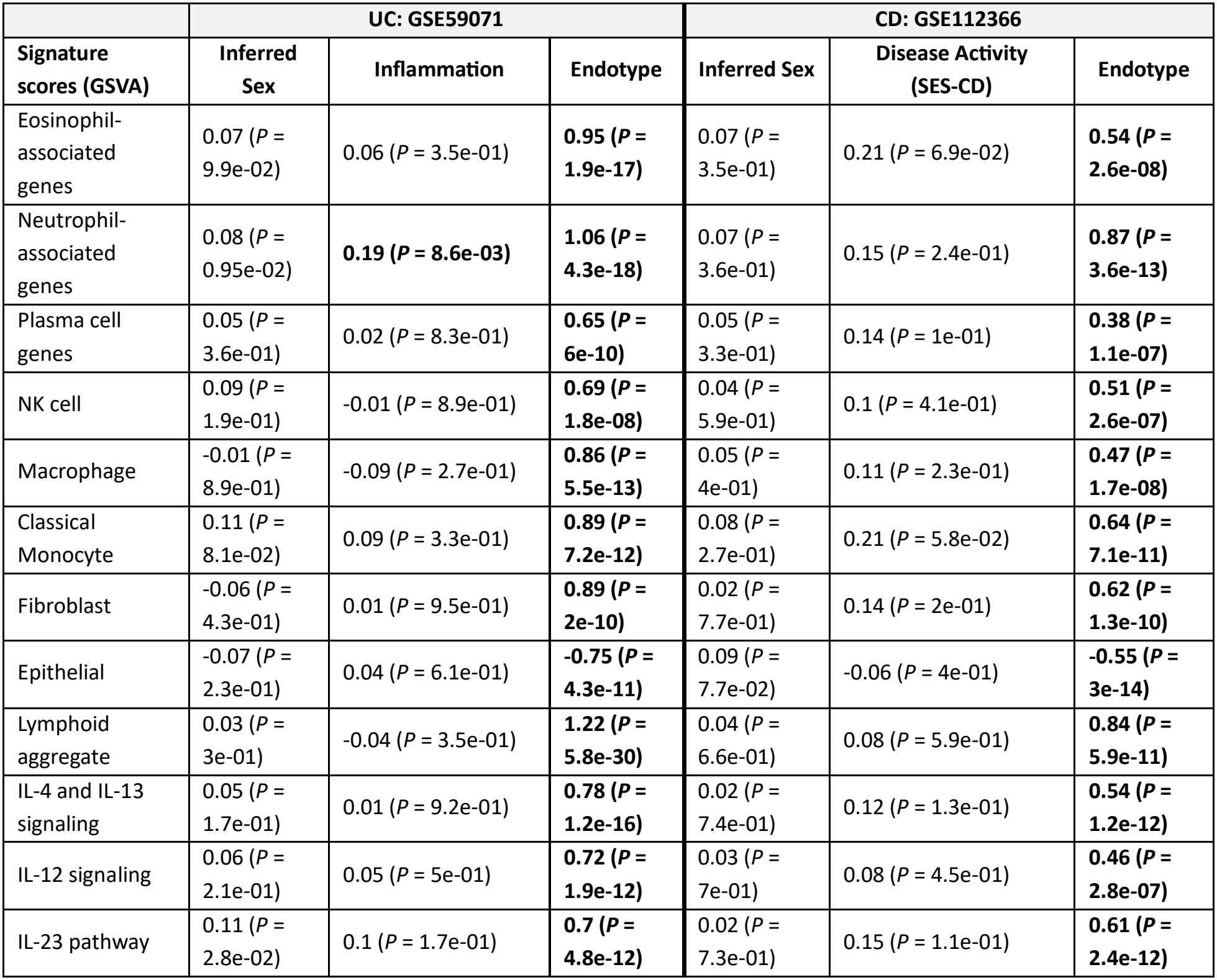
Regressions modeling IBD-relevant biology using three covariates (inferred sex, inflammation or endoscopic disease activity, and endotype label (A vs. C)). Twelve independent regressions were run, one for each table row. The endotype covariate is highly associated with IBD-relevant biology, showing that endotypes capture additional disease signal that is not fully represented in clinically observable metrics such as inflammation or endoscopic disease activity.

|  | **UC: GSE59071** |  |  | **CD: GSE112366** |  |  |
| **Signature scores (GSVA)** | **Inferred Sex** | **Inflammation** | **Endotype** | **Inferred Sex** | **Disease Activity (SES-CD)** | **Endotype** |
|---|---|---|---|---|---|---|
| Eosinophil-associated genes | 0.07 (*P* = 9.9e-02) | 0.06 (*P* = 3.5e-01) | **0.95 (*P* = 1.9e-17)** | 0.07 (*P* = 3.5e-01) | 0.21 (*P* = 6.9e-02) | **0.54 (*P* = 2.6e-08)** |
| Neutrophil-associated genes | 0.08 (*P* = 0.95e-02) | **0.19 (*P* = 8.6e-03)** | **1.06 (*P* = 4.3e-18)** | 0.07 (*P* = 3.6e-01) | 0.15 (*P* = 2.4e-01) | **0.87 (*P* = 3.6e-13)** |
| Plasma cell genes | 0.05 (*P* = 3.6e-01) | 0.02 (*P* = 8.3e-01) | **0.65 (*P* = 6e-10)** | 0.05 (*P* = 3.3e-01) | 0.14 (*P* = 1e-01) | **0.38 (*P* = 1.1e-07)** |
| NK cell | 0.09 (*P* = 1.9e-01) | -0.01 (*P* = 8.9e-01) | **0.69 (*P* = 1.8e-08)** | 0.04 (*P* = 5.9e-01) | 0.1 (*P* = 4.1e-01) | **0.51 (*P* = 2.6e-07)** |
| Macrophage | -0.01 (*P* = 8.9e-01) | -0.09 (*P* = 2.7e-01) | **0.86 (*P* = 5.5e-13)** | 0.05 (*P* = 4e-01) | 0.11 (*P* = 2.3e-01) | **0.47 (*P* = 1.7e-08)** |
| Classical Monocyte | 0.11 (*P* = 8.1e-02) | 0.09 (*P* = 3.3e-01) | **0.89 (*P* = 7.2e-12)** | 0.08 (*P* = 2.7e-01) | 0.21 (*P* = 5.8e-02) | **0.64 (*P* = 7.1e-11)** |
| Fibroblast | -0.06 (*P* = 4.3e-01) | 0.01 (*P* = 9.5e-01) | **0.89 (*P* = 2e-10)** | 0.02 (*P* = 7.7e-01) | 0.14 (*P* = 2e-01) | **0.62 (*P* = 1.3e-10)** |
| Epithelial | -0.07 (*P* = 2.3e-01) | 0.04 (*P* = 6.1e-01) | **-0.75 (*P* = 4.3e-11)** | 0.09 (*P* = 7.7e-02) | -0.06 (*P* = 4e-01) | **-0.55 (*P* = 3e-14)** |
| Lymphoid aggregate | 0.03 (*P* = 3e-01) | -0.04 (*P* = 3.5e-01) | **1.22 (*P* = 5.8e-30)** | 0.04 (*P* = 6.6e-01) | 0.08 (*P* = 5.9e-01) | **0.84 (*P* = 5.9e-11)** |
| IL-4 and IL-13 signaling | 0.05 (*P* = 1.7e-01) | 0.01 (*P* = 9.2e-01) | **0.78 (*P* = 1.2e-16)** | 0.02 (*P* = 7.4e-01) | 0.12 (*P* = 1.3e-01) | **0.54 (*P* = 1.2e-12)** |
| IL-12 signaling | 0.06 (*P* = 2.1e-01) | 0.05 (*P* = 5e-01) | **0.72 (*P* = 1.9e-12)** | 0.03 (*P* = 7e-01) | 0.08 (*P* = 4.5e-01) | **0.46 (*P* = 2.8e-07)** |
| IL-23 pathway | 0.11 (*P* = 2.8e-02) | 0.1 (*P* = 1.7e-01) | **0.7 (*P* = 4.8e-12)** | 0.02 (*P* = 7.3e-01) | 0.15 (*P* = 1.1e-01) | **0.61 (*P* = 2.4e-12)** |

**Supplementary table S3 (<u>SEPARATE FILE</u>): Expression pattern of CD-associated GWAS genes across CD endotypes.** Genes presented in the order of gradient of expression - Epithelial-intact> Inflammatory > High fibro-inflammatory (E>I>FI) or E<I<FI.

**Supplementary table S4 (SEPARATE FILE): Expression pattern of UC-associated GWAS genes across UC endotypes.**

**Supplementary table S5 (SEPARATE FILE): Differential expression results for endotype comparisons for epithelial cells, fibroblasts, and neutrophils.**

**Supplementary table S6 (SEPARATE FILE): Performance metrics of Elastic-Net endotype classifiers in training and independent validation cohorts for ulcerative colitis and Crohn’s disease.**

**Supplementary table S7 (SEPARATE FILE): AI-derived histopathologic features categorized by monotonic increases or decreases from Epithelial-intact to Inflammatory to High Fibro-inflammatory endotypes.**

